# Computational Electrophysiology with Drude Polarizable Force Fields Reveals Distinct Membrane Translocation Dynamics of Arginine-Rich Peptides

**DOI:** 10.64898/2026.12.06.771659

**Authors:** Sahil Soni, Tillmann Utesch, Barth van Rossum, Han Sun

## Abstract

Cationic cell-penetrating peptides (CPPs) have attracted increasing attention for their ability to cross cellular membranes and facilitate intracellular delivery of macromolecular cargo, including proteins. Recent experimental and computational studies suggest that transient aqueous membrane pores provide a major pathway for direct CPP translocation, with transmembrane voltage playing a critical role in pore formation. Here, we provide atomistic insights into membrane pore formation and consecutive translocation of multiple polyarginine peptides (R_10_) using polarizable molecular dynamics (MD) simulations under controlled transmembrane voltage. Compared with conventional additive force-field simulations, polarizable Drude simulations revealed substantially faster peptide translocation and larger, more hydrated membrane pores. These differences were accompanied by weaker peptide–membrane interactions and environment-dependent water polarization, highlighting the potential role of explicit electronic polarizability in membrane translocation. Moreover, the simulations captured consecutive peptide translocation events, revealing how changes in the transmembrane electrostatic environment may influence subsequent peptide passage. Together, our findings elucidate key molecular features of voltage-dependent polyarginine translocation and establish a computational framework for systematically investigating how ionic conditions, membrane composition, and peptide properties influence membrane translocation mechanisms and efficiency.

## Introduction

Efficient intracellular delivery strategies are increasingly needed, as many therapeutically relevant targets are located inside cells, while the delivery of macromolecular therapeutics across cellular membrane remains a major challenge.^1,2^ Among various delivery approaches, cell-penetrating peptides (CPPs) have attracted increasing attention as carriers for proteins, nucleic acids, and other bioactive macromolecules owing to their small size, chemical versatility, and potential to facilitate cytosolic delivery while overcoming endosomal entrapment.^3–5^ Among the different classes of CPPs, polycationic arginine-rich peptides have been extensively investigated.^6–8^ Previous studies have shown that the mechanisms by which these peptides reach the cytosol depend strongly on peptide concentration, membrane composition, cargo attachment, and the electrochemical state of the membrane, with both endocytic uptake and direct membrane translocation contributing under different conditions.^6,9–12^ More recently, Hackenberger and colleagues introduced cell-surface-anchored arginine-rich CPP additives that further enhance direct cytosolic delivery, highlighting the potential of membrane-localized CPPs to overcome the limitation of conventional intracellular delivery strategies.^13–15^

Although cellular imaging and single-molecule microscopy of fluorescently labeled polycationic peptides provides experimental evidence for their direct translocation across cellular membranes, current experimental techniques lack the spatial and temporal resolution required to resolve the underlying molecular mechanisms due to the highly transient nature of this process.^16–19^ So far, the most direct information describing the atomistic details of these processes has come from molecular dynamics (MD) simulations.^11,20–23^ Several independent studies have highlighted the critical role of the transmembrane potential in promoting pore opening and revealed the formation of aqueous pores connecting the intracellular and extracellular compartments, thereby facilitating the passage of hydrophilic polycationic peptides along the electrochemical gradient.^11,12,15,18,21^ In our recent experimental and computational study, we further proposed that CPP additives accumulate at the cell surface, locally increase the transmembrane potential, and thereby promote pore nucleation and subsequent CPP translocation.^15^

It should be noted, however, that to the best of our knowledge, previous MD simulations describing CPP translocation have exclusively employed additive force fields, in which atomic partial charges remain fixed,^24^ or coarse-grained force fields, in which multiple atoms are grouped into larger interaction sites to reduce system complexity and improve computational efficiency.^11,12,15,20,25^ These models do not explicitly account for changes in electronic polarization as a peptide moves between bulk water, the lipid interface, and a confined water pore within the low-dielectric bilayer interior.^26,27^ Vorobyov and Allen have previously demonstrated that including lipid electronic polarizability brings the calculated membrane dipole potential closer to experimental estimates.^28^ Furthermore, given the essential role of the transmembrane voltage in driving the translocation of these highly charged peptides, explicitly accounting for electronic polarization is particularly important for accurately describing the underlying molecular processes.^21,26,28,29^ In the Drude model^26,30^, electronic polarizability is represented by an auxiliary charged particle attached to its parent atom through a harmonic spring. The local electric field displaces this particle, inducing a dipole that dynamically responds to changes in the surrounding environment.^26,27^ The Drude polarizable force field has been further extended to saturated and unsaturated zwitterionic lipids^29,30^, providing a suitable framework for molecular simulations of CPP translocation.

Introducing and maintaining a transmembrane potential is important for the MD simulations of CPP translocation for two main reasons: (1) as discussed above, a sufficiently high transmembrane voltage is required to promote and maintain pore formation;^12,15,21^ and (2) previous studies have demonstrated that the transmembrane voltage is the main driving force for the translocation of highly charged decaarginine (R_10_) peptides through aqueous pores, whereas the neutral decaglycine control (G_10_) did not translocate under the same conditions.^15,31^ Computationally, including the transmembrane voltage generally relies on two approaches. The first involves applying an external electric field across the simulation box.^32,33^ The second approach, known as Computational electrophysiology (CompEL), employs a double-bilayer setup and generates a transmembrane potential by maintaining an ionic imbalance across the lipid bilayers.^34,35^ CompEL more closely mimics physiological conditions, in which the transmembrane voltage is similarly generated by differences in ionic concentrations between the extracellular and intracellular compartments. Despite the widespread application of CompEL in the simulations of various voltage-driven chemical and biological processes, this method has so far been only implemented in the GROMACS simulation package^34^, which is less efficient for simulations employing the Drude polarizable force field.^36,37^

To enable simulations of CPP translocation using the Drude polarizable force field, we developed here a custom CompEL implementation in OpenMM (v8.2)^38^ that supports both additive and Drude polarizable force fields, with explicit handling of the auxiliary Drude particles. Using this implementation, we systematically compared the translocation efficiency and underlying mechanism of R_10_ across a model 1-palmitoyl-2-oleoyl-sn-glycero-3-phosphocholine (POPC) lipid bilayer under a controlled transmembrane voltage using both additive and Drude polarizable force fields. In addition, peptide concentration and peptide-peptide interaction may influence local membrane integrity and peptide-membrane interactions.^39–41^ Furthermore, an initial translocation event may alter the membrane morphology encountered by subsequent peptides. Therefore, we also compared systems containing either single or multiple R_10_ peptides under identical CompEL conditions to investigate these effects and their potential influence on successive R_10_ translocation. Our results reveal distinct membrane translocation dynamics of arginine-rich peptides between additive and polarizable force fields, highlighting the importance of explicitly accounting for electronic polarization in describing the molecular mechanisms of CPP translocation.

## Results and Discussion

### CompEL implementation in OpenMM maintains ionic imbalance during pore formation

MD-based CompEL is a widely used computational approach for maintaining a transmembrane potential across the simulation box under near-physiological conditions^34,35^ **(Figure 1A, B)** and has been extensively applied to simulations of ion conduction through ion channels and transporters. More recently, this approach has been extended by our group and others to simulations of cationic peptide translocation.^15,31^ Here, we implemented the CompEL workflow in OpenMM, enabling simulations of cationic peptide translocation under controlled transmembrane voltages while supporting the use of the Drude polarizable force field. The implementation details are described in the Method section.

**Figure 1.**
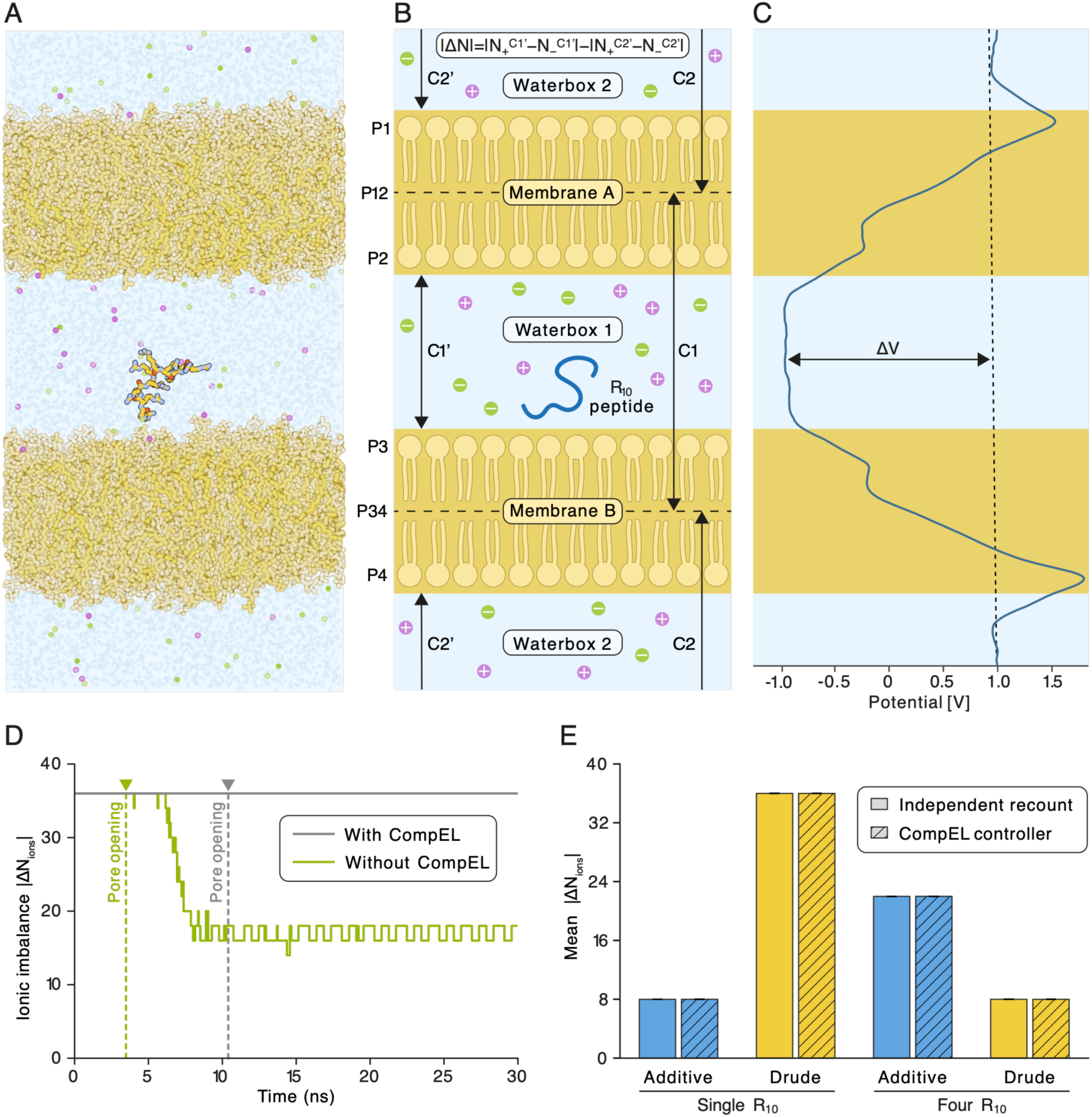
Computational electrophysiology setup and validation of ionic-imbalance control. (**A)** Starting configuration of the single-peptide system containing two parallel POPC lipid bilayers, two aqueous compartments with ions, and an R10 peptide. **(B)** Schematic representation of the simulation system, showing the membrane planes P1, P2 and P3, P4 and their mid planes P12 and P34 respectively, the water compartments, the ion-counting compartments C1 and C2, the ion-swapping compartments C1’ and C2’, and the initial location of the R10 peptide. **(C)** Transmembrane electrostatic-potential profile, showing the prescribed potential difference of approximately 2 V across both membranes. **(D)** Time evolution of the ionic imbalance with and without the active CompEL controller exemplary shown for the Drude four R10 model. In the absence of CompEL, the initial imbalance decreases as ions diffuse through the membrane pore, whereas the CompEL controller maintains the target imbalance. **(E)** Mean absolute ionic imbalance, |ΔN_ions_|, obtained across all CompEL simulation replicas for the single– and four-peptide additive and Drude systems. Solid and hatched bars correspond to independent ion recounting and the CompEL-controller calculation, respectively. Error bars denote the standard deviation across simulation replicas, which is between 0 to 1 in all cases. The target values were 8 and 36 ions for the single- and four-peptide additive systems, respectively, and 22 and 8 ions for the single– and four-peptide Drude systems, respectively.

Our previous MD simulations using additive force fields demonstrated that a transmembrane voltage of ∼2 V reliably induces pore formation on sub-microsecond timescales while preserving overall membrane integrity.^15^ We therefore applied here similar voltages in both setups **(Figure 1C)**, although different ionic imbalances were needed to achieve these voltages with the additive and Drude force fields despite comparable simulation box sizes (see Methods section 1.1). In general, a larger ionic imbalance is required in simulations employing the Drude polarizable force field than in those employing the additive one, which likely arises from the distinct dielectric responses of the two force fields. To validate our OpenMM CompEL implementation, we monitored cation and anion numbers in each compartment throughout the entire trajectory. Specifically, we calculated |ΔN_ions_| for each trajectory according to equation (1),

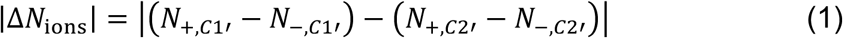

where N₊ and N₋ denote the numbers of monovalent cation and anion in compartments C1’ and C2’, respectively and |ΔN_ions_| represents the difference in net ionic charge between the two compartments, excluding the charge of the R_10_ peptides **(Figure 1B)**. Although peptide charges are excluded from the CompEL ion-swapping criterion, they contribute to the overall electrostatic charge distribution and thus influence the resulting transmembrane potential. As shown in **Figure 1D**, with CompEL active, the ionic imbalance remained close to the prescribed target value of |ΔN_ions_| = 36 ions throughout a representative Drude simulation trajectory, even after pore opening. In contrast, without CompEL, the initial imbalance of 36 ions rapidly decreased to approximately 16 to 18 ions as a result of ion diffusion through the membrane pore. Further ion exchange appeared to stop upon near-complete pore closure, with the remaining fluctuations in ionic imbalance likely arising from minor system drift that altered the compartment assignment of ions near the compartment boundaries. Across all production simulation replica with active CompEL, the ion imbalance was consistently maintained at the respective target values: 8 and 36 ions for the single– and four-peptide systems with the additive force field, and 22 and 8 ions for the corresponding systems with the Drude polarizable force field **(Figure 1E and Figure S1)**. The ion imbalance was monitored using both the implemented CompEL controller and an independent ion-counting algorithm (see Method 2.3). Notably, following peptide translocation, a decrease in the transmembrane potential was observed (**Figure S2)**, consistent with the contribution of the peptide charge to the electrostatic potential. This observation agrees with our previous simulations using the GROMACS CompEL implementation with an additive force field^15^, indicating that the OpenMM implementation reproduces similar qualitative behaviour.

### Cationic R_10_ peptide translocation through membrane pore observed in both additive and Drude simulations

Using the newly implemented CompEL controller in OpenMM^38^, we performed simulations with both the additive CHARMM36m^24^ and polarizable Drude force fields^26^, employing simulation systems comprising two POPC bilayers and either one or four R_10_ peptides. To assess the effects of force-field choice and peptide concentration on membrane integrity, we characterized the area per lipid and bilayer thickness before and after pore formation. Notably, despite employing the same barostat settings for both force fields, the lipid bilayers in the Drude simulations exhibited a smaller thickness and a correspondingly larger area per lipid prior to pore formation than those in the additive simulations **(Figure 2A, B)**. For both force fields, increasing the number of R_10_ peptides from one to four resulted in further membrane thinning. Notably, a previous computational study comparing the structural properties of POPC bilayers using additive and polarizable Drude force fields reported a smaller bilayer thickness in the additive simulations than in the Drude simulations^29^, in contrast to the trend observed in the present study. However, the bilayers in both simulation setups in the previous study without applying transmembrane potential were thicker than those observed in our present simulations. We hypothesize that these differences arise, at least in part, from the applied transmembrane potential in our simulations, which can induce membrane thinning through electrostriction. The distinct electrostatic and dielectric responses of the two force fields may result in different degrees of voltage-induced membrane thinning, potentially accounting for the reversed trend in bilayer thickness observed here. Given that previous MD studies have highlighted the importance of membrane thinning in reducing the energetic cost of pore nucleation,^42–45^ the reduced bilayer thickness observed in our Drude simulations may have important implications for the energetics and kinetics of pore formation. Additionally, we noted that pore formation was accompanied by changes in bilayer thickness not only in the pore-containing membrane but also in the membrane that remained intact, with more pronounced changes observed in the Drude simulations **(Figure 2C, D and Figure S3)**.

**Figure 2.**
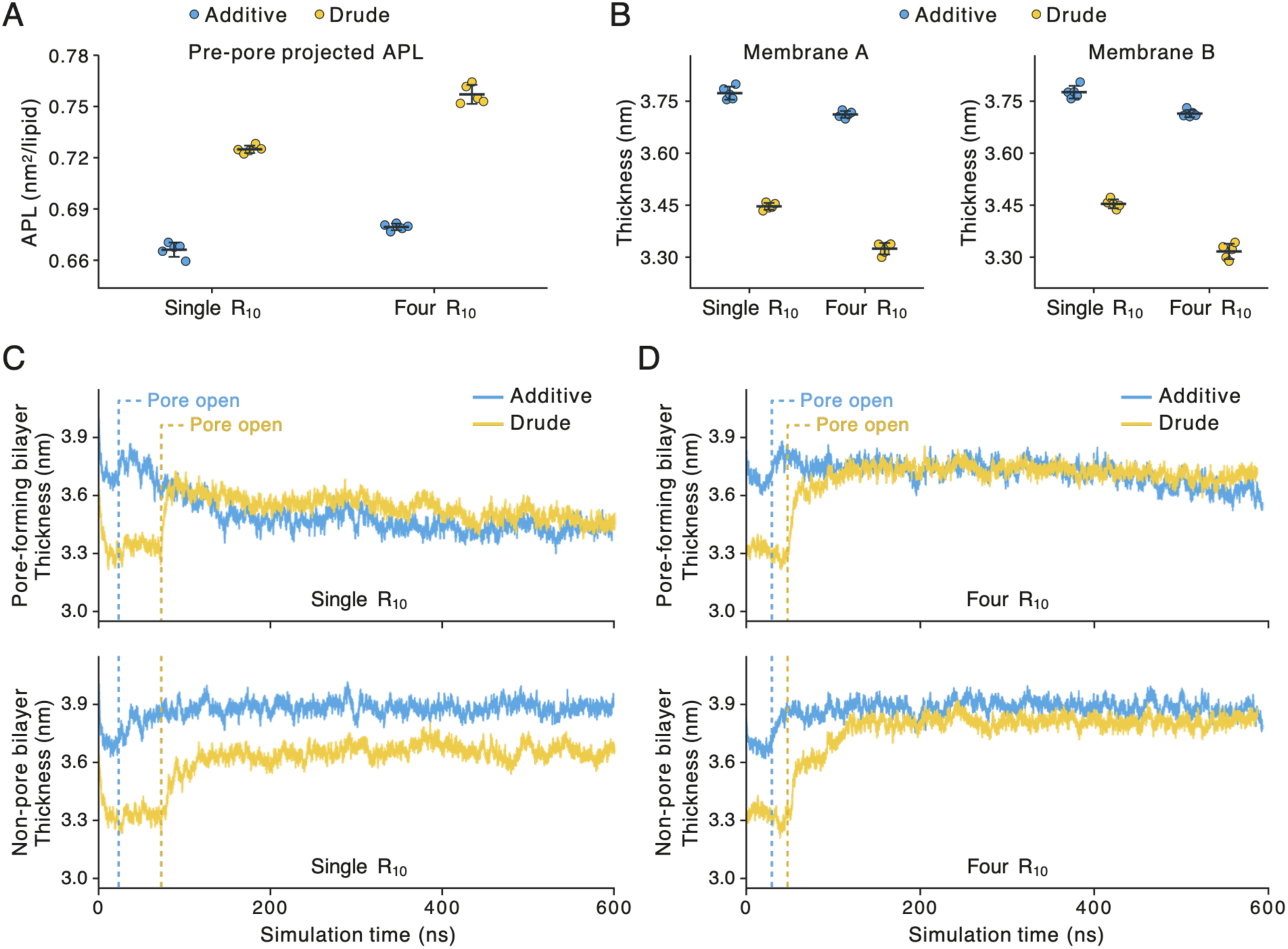
Membrane area per lipid and bilayer thickness in additive and Drude simulations. **(A)** Projected area per lipid (APL) for the single– and four-R₁₀ systems, averaged over the initial 0–8 ns of each trajectory, before pore formation. **(B)** Pre-pore thickness of membranes A and B. Dots represent individual replicas, with summary values shown as mean ± SD across replicas. **(C, D)** Bilayer thickness over 600 ns for representative replica of the single-R₁₀ (C) and four-R₁₀ (D) systems. Upper and lower panels show the pore-forming and non-pore-forming bilayers, respectively. Dashed vertical lines mark pore opening in the corresponding simulation. Additive and Drude results are shown in blue and yellow, respectively.

Visual inspection of the additive and Drude simulation trajectories revealed five distinct stages of peptide translocation: (1) pore opening, (2) initiation of peptide translocation, (3) peptide passage through the membrane, (4) completion of translocation, and (5) pore closure **(Figure 3A-F)**. Although both force fields exhibited a broadly similar translocation behaviour, notable differences emerged in the translocation dynamics. In particular, complete dissociation of the peptide from the membrane following translocation was not observed within the simulated timescale with the additive force field **(Figure 3F and Video S1)**, consistent with previous additive simulations in GROMACS.^15^ Instead, the cationic peptide remained partially embedded in the membrane, maintaining substantial peptide-lipid interactions, as discussed more in detail below. In contrast, complete peptide translocation was observed in the single-peptide Drude simulations, with the peptide fully dissociated from the membrane by the end of each simulation **(Figure 3F and Video S2)**.

**Figure 3.**
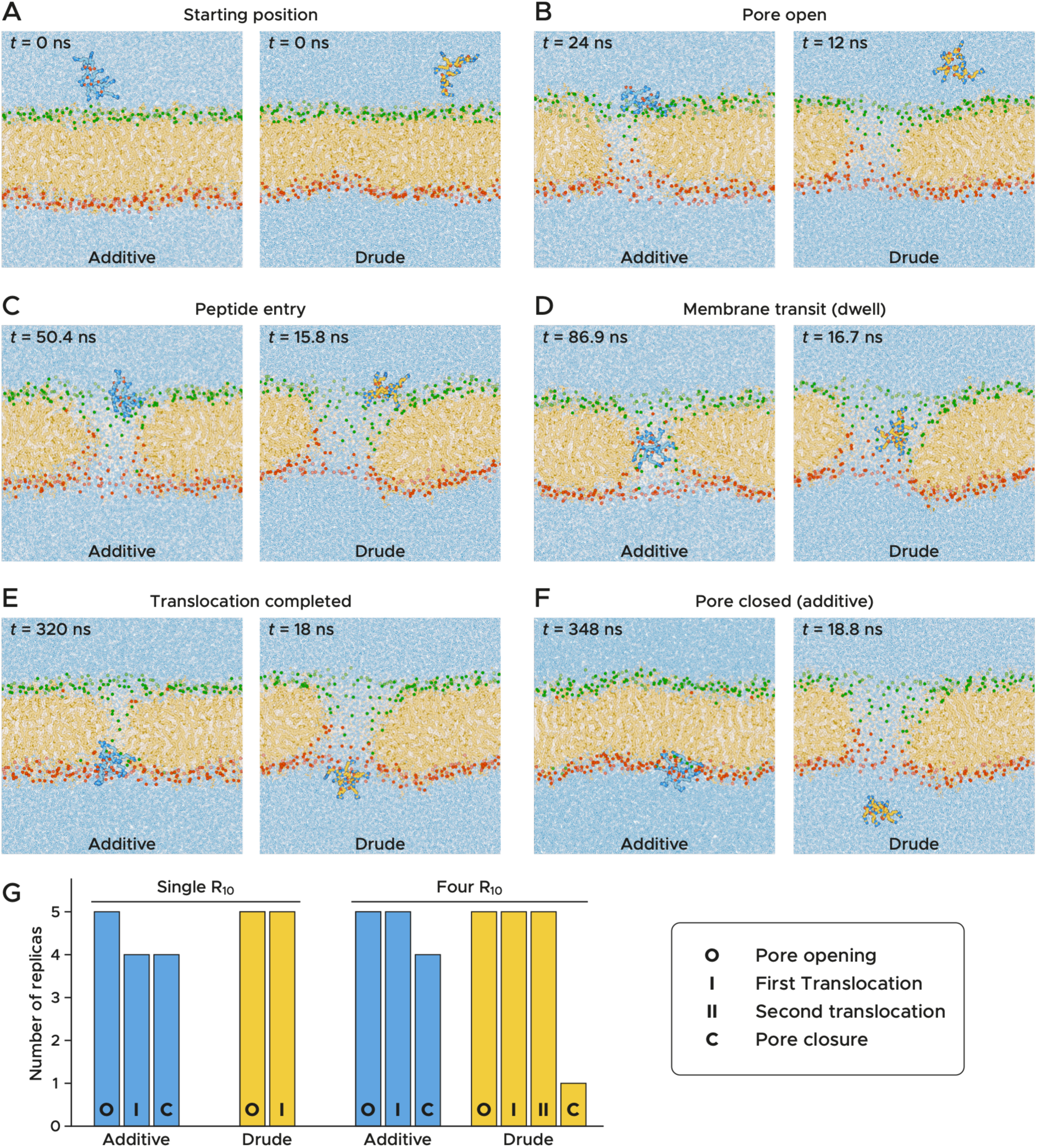
Representative snapshots and occurrence of translocation-associated membrane events in single– and four-peptide simulations. (A–F) Paired snapshots from single-peptide R_10_ simulations performed with the additive and Drude force fields during the 600 ns trajectories, illustrating distinct stages of peptide translocation, including pore opening, peptide entry, membrane transit, completion of translocation, and subsequent pore closure. **(G)** Number of simulation replicas in which pore opening, first peptide translocation, second peptide translocation, and pore closure were observed in the single– and four-peptide systems with the additive and Drude force fields.

To further quantify these differences, we compared the occurrence of key translocation events across individual replicas of all four simulation setups **(Figure 3G)**. The numbers of replicas exhibiting pore opening and peptide translocation were broadly comparable across the four systems. However, pore closure differed markedly between the force fields. Whereas most additive simulations exhibited pore closure, this event was observed in only one Drude replica containing four R_10_ peptides. The prolonged pore lifetime in the Drude simulations also permitted two peptide translocation events in most of the simulation replicas **(Video S3)**. We attribute this difference primarily to the distinct ionic imbalances required to establish comparable initial transmembrane potentials with the two force fields. Translocation of a positively charged peptide reduces the transmembrane potential despite the maintained ionic imbalance, with the relative reduction being particularly pronounced in the additive simulations, where the ion gradient dropped from +18 to −2 **(Table S1)** and the potential nearly vanished **(Figure S2)**. In contrast, the ion gradient remained positive from +32 to +12 in the Drude simulations **(Table S1) and** retained a transmembrane potential of approximately 0.5-0.7 V following one peptide translocation **(Figure S2)**, which may stabilize the membrane pore and delay its closure, allowing a second peptide to translocate. These results highlight again the importance of the transmembrane voltage in membrane pore formation.

### Force-field polarization strongly alters the kinetics of R_10_ translocation

Beyond comparing the occurrence of individual translocation-associated events, we further analyzed their timing across all systems and replicas **(Figure 4A-E and Figure S4)**. Pore-opening times exhibited substantial replica-to-replica variability with both force fields and in both single– and four-R_10_ systems, with no pronounced systematic differences between them. This variability may partly reflect subtle differences in the transmembrane potentials established across the different systems and replicas **(Figure S5)**. The major kinetic difference emerged following R_10_ insertion into the membrane. In the additive simulations, the mean membrane transit times, defined as the time required for the peptide to move from one membrane leaflet to the opposite leaflet, were 82.8 ± 16.0 ns and 81.4 ± 32.1 ns for the single– and four-peptide systems, respectively, compared with only 6.9 ± 5.6 ns and 7.2 ± 4.3 ns in the corresponding Drude simulations (**Figure 4E**). These values correspond to approximately 12-fold and 11-fold longer transit times with the additive force field, respectively. Notably, all measured membrane transit times in the additive simulations exceeded those in the Drude simulations. This difference is also evident when visualizing the representative trajectories (**Videos S1 and Video S2**).

**Figure 4.**
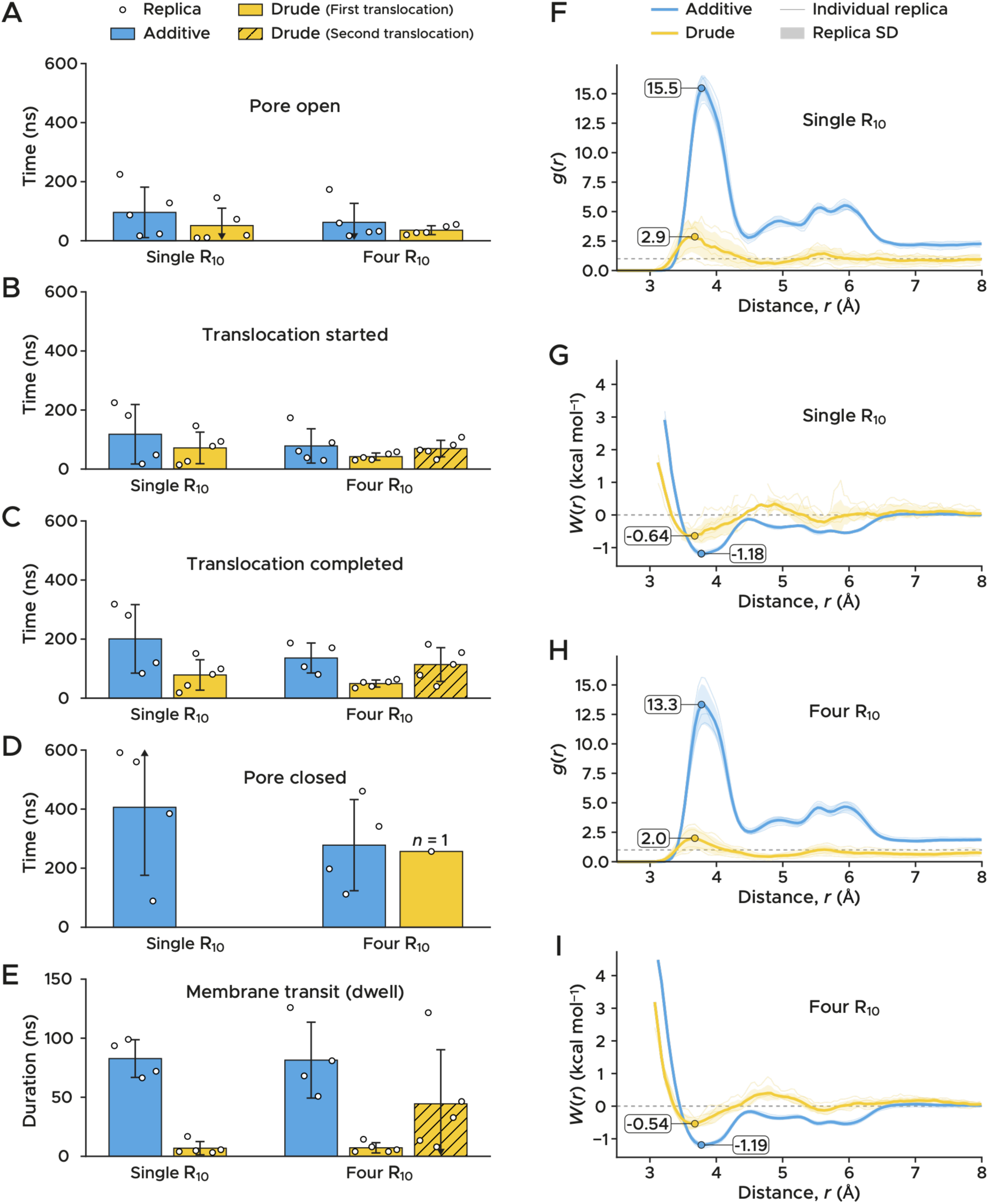
Force-field dependence of pore-formation kinetics, peptide-translocation times, and guanidinium–phosphate association. (A–E) Timing of pore opening, peptide entry, translocation completion, pore closure, and membrane transit (dwell), respectively, for the single– and four-peptide systems, using both additive and Drude polarizable force fields. Bars show the mean ± standard deviation, and open circles indicate individual replicas. Pore-closure times are shown only for systems in which pore closure was detected; (*n = 1*) denotes a single observed event. **(F and H)** Guanidinium–phosphate radial distribution functions, (*g(r)*), for the single– and four-peptide systems, respectively. **(G and I)** Corresponding effective interaction profiles, (*W(r)*), calculated from the radial distribution functions for the single– and four-peptide systems, respectively. Blue and yellow indicate the additive and Drude force fields, respectively. In panels **F–I**, thick lines represent averages across replicas, thin lines show individual-replica profiles, and shaded regions denote the standard deviation.

This kinetic difference appears to arise primarily from differences in R_10_-membrane interactions, with R_10_ spending more time within the aqueous membrane pore and accompanied by longer association with the lower leaflet for extended periods after crossing the bilayer **(Video S1)**. In contrast, the Drude simulations exhibited substantially faster peptide passage and release from the membrane **(Video S2)**. The larger initial charge imbalance in the Drude simulations may also contribute to this kinetic difference. Thus, despite their approximately three– to four-fold higher computational cost,^37^ Drude simulations enable more efficient sampling of complete peptide translocation events within accessible simulation timescale compared with additive simulations. This advantage could facilitate future systematic investigations into how membrane composition and complexity, as well as the sequence and physiochemical properties of cationic peptides, influence their translocation efficiency.

As discussed above, two R_10_ translocation events were observed in several Drude trajectories in which four R_10_ peptides were initially placed in the same aqueous compartment. In some trajectories, the two events occurred consecutively across the same membrane with distinct time interval **(Figure S6A and Video S3)**, whereas in others, two peptides crossed the same membrane within an overlapping time interval. In addition, trajectories were observed in which water pores formed simultaneously in both membranes, allowing peptides to translocate through both pores **(Video S4)**. These results demonstrate that both lipid bilayers can independently undergo pore formation and support peptide translocation. Notably, the membrane transit time of the second peptide was considerably longer than that of the first, a trend consistently observed across all relevant replicas **(Figure S6B)**. This prolonged transit coincided with a reduced transmembrane potential and a reorganized membrane electrostatic profile following the first peptide translocation **(Figure S2)**, suggesting that subsequent peptide passage occurred under substantially altered electrostatic conditions. Indeed, previous experimental and computational studies have independently shown strong membrane-potential dependence of direct translocation for cationic CPPs, including polyarginine sequences.^12,15,21^ Our present simulations revealed that, despite the reduced membrane potential following the first translocation event, the second peptide in Drude simulations still exhibited a substantially shorter transit time than the first translocation events observed in the additive simulations **(Figure 4E)**. Furthermore, in the Drude simulations, the second peptide completely dissociated from the membrane even after the transmembrane potential had dissipated **(Video S3)**. These findings further suggest that the reduction in transmembrane potential accompanying the passage of the cationic R₁₀ peptide through the pore is not the only factor responsible for the prolonged membrane association observed in the additive simulations.

### Weaker R_10_-membrane leaflet interactions in Drude simulations

As discussed above, R_10_ exhibited substantially shorter residence times at the membrane leaflet in the Drude simulations than in the additive simulations, suggesting weaker association between the arginine guanidinium groups and phospholipid phosphate groups. To investigate this difference, we calculate the guanidinium-phosphate radial distribution functions (RDFs) for both force fields. The additive simulations exhibited indeed a substantially higher first-shell peak than the Drude simulations **(Figure 4F/H)**, indicating a greater probability of close-contact guanidinium-phosphate configurations. Transformation of the RDFs into effective association energy profiles based on Boltzmann relation (see Method section 3.3) revealed a deeper first-shell minimum in the additive simulations than in the Drude simulations **(Figure 4G/I)**. These results suggest weaker local guanidium-phosphate contacts in the Drude simulations, providing a possible molecular explanation for the prolonged membrane residence of R_10_ observed with this force field.

This finding is particularly relevant because interactions between oppositely charged groups are sensitive to the nonbonded parameterization of fixed-charge force fields. Yoo and Aksimentiev showed that standard fixed-charge CHARMM and AMBER models can overestimate interactions between charged amine groups and carboxylate or phosphate groups in several benchmark systems, and developed pair-specific NBFIX corrections to improve agreement with experimental data.^46^ Similarly, excessive ion binding to phospholipid headgroups has also been reported in CHARMM membrane simulations.^47^ In the present study, the additive simulations employed the standard CHARMM36m^24^ protein and CHARMM36 lipid force fields,^48^ including their existing NBFIX parameters, without introducing an additional pair-specific NC2-O2L correction for arginine guanidinium–POPC phosphate interactions. Nevertheless, the stronger guanidinium-phosphate association observed in the additive simulations does not necessarily indicate overestimation of this specific interaction. Indeed, a previous comparison of additive and Drude force fields for amino-acid adsorption onto graphene revealed that the additive model underestimated the absorption of several charged and aromatic amino acids relative to the polarizable model, highlighting the environment-dependent nature of these differences.^49^ Thus, our comparison does not establish whether the stronger association in the additive simulations reflects over binding, or whether the weaker association in the Drude simulations more accurately reproduces experimental behaviour. Rather, our results demonstrate that the two force fields produce markedly different guanidinium-phosphate association profiles under otherwise comparable membrane and voltage conditions. Importantly, the weaker guanidinium-phosphate association observed in the Drude simulations provides a plausible molecular explanation for the reduced retention of R_10_ at the lower membrane leaflet following passage through the bilayer core, facilitating more rapid completion of membrane translocation.

In addition, from our simulations, we noted that multiple R_10_ peptides did not form stable higher-order aggregate before membrane passage. Instead, translocation occurred predominantly through individual peptide movements, with R_10_ molecules approaching and crossing the hydrated membrane pore without clustering **(Video S3 and Video S4)**. This observation aligns with recent additive CompEL simulations involving multiple R_9_ peptides, which also remained largely monomeric.^31^ Furthermore, the presence of additional R_10_ molecules did not noticeably accelerate the first translocation event in the Drude simulations **(Figure 4B)**. Interestingly, previous experimental and computational studies have shown that R_10_ can self-associate under specific solution conditions. SAXS and NMR measurements provided evidence for R_10_ dimers or oligomers, while umbrella-sampling simulations using AMBER force fields revealed favorable R_10_-R_10_ association and identified a C-terminal interaction motif contributing to dimer formation.^50^ Future studies are needed to systematically investigate how peptide concentration, ionic conditions, or membrane interactions influence higher-order aggregation and its potential impact on membrane translocation.

### Drude simulations yield larger and more hydrated water pores

We next characterized the dimensions of the membrane pores formed in simulations with both force fields. For both the single– and four-R_10_ systems, the Drude simulations yielded larger maximum pore sizes, as quantified by either the XY span, following our previous work^15^, or the clearance diameter **(Figure 5A and Figure S7B)**. While the XY span captures the lateral extent of the pore, the clearance diameter estimates the size of a circular opening at its narrowest constriction by doubling the shortest distance to the surrounding lipid atom surfaces **(Figure S7-S8)**. The maximum XY spans exceeded the corresponding clearance diameters, reflecting the irregular and often elongated pore cross-sections of the pore **(Figure S9)**. For the single R_10_ system, the maximum XY span increased from 3.03 ± 0.53 nm in the additive simulations to 4.20 ± 0.59 nm in the Drude simulations, while for the four R_10_ system, it increased from 2.51 ± 0.39 nm to 4.08 ± 0.54 nm **(Figure 5A)**. A similar trend was observed for the mean pore diameters, whereas the minimum pore diameters remained similarly small in both force fields **(Figure S7A, C)**. The larger pores observed in the Drude simulations were accompanied by greater hydration level, with both mean and maximum water occupancy within the pore region exceeding those in the additive simulations for both systems **(Figure 5B and Figure S7D-E)**. It should be noted that previous experimental studies using fluid-phase markers estimated the CPP-associated aqueous pore diameters of approximately 2–5 nm.^12^ The pore dimensions observed in the Drude simulations fall within this experimentally inferred range, supporting the experimental evidence that transient aqueous membrane pores serve a primary pathway for protein translocation in cationic peptide-based delivery systems.

**Figure 5.**
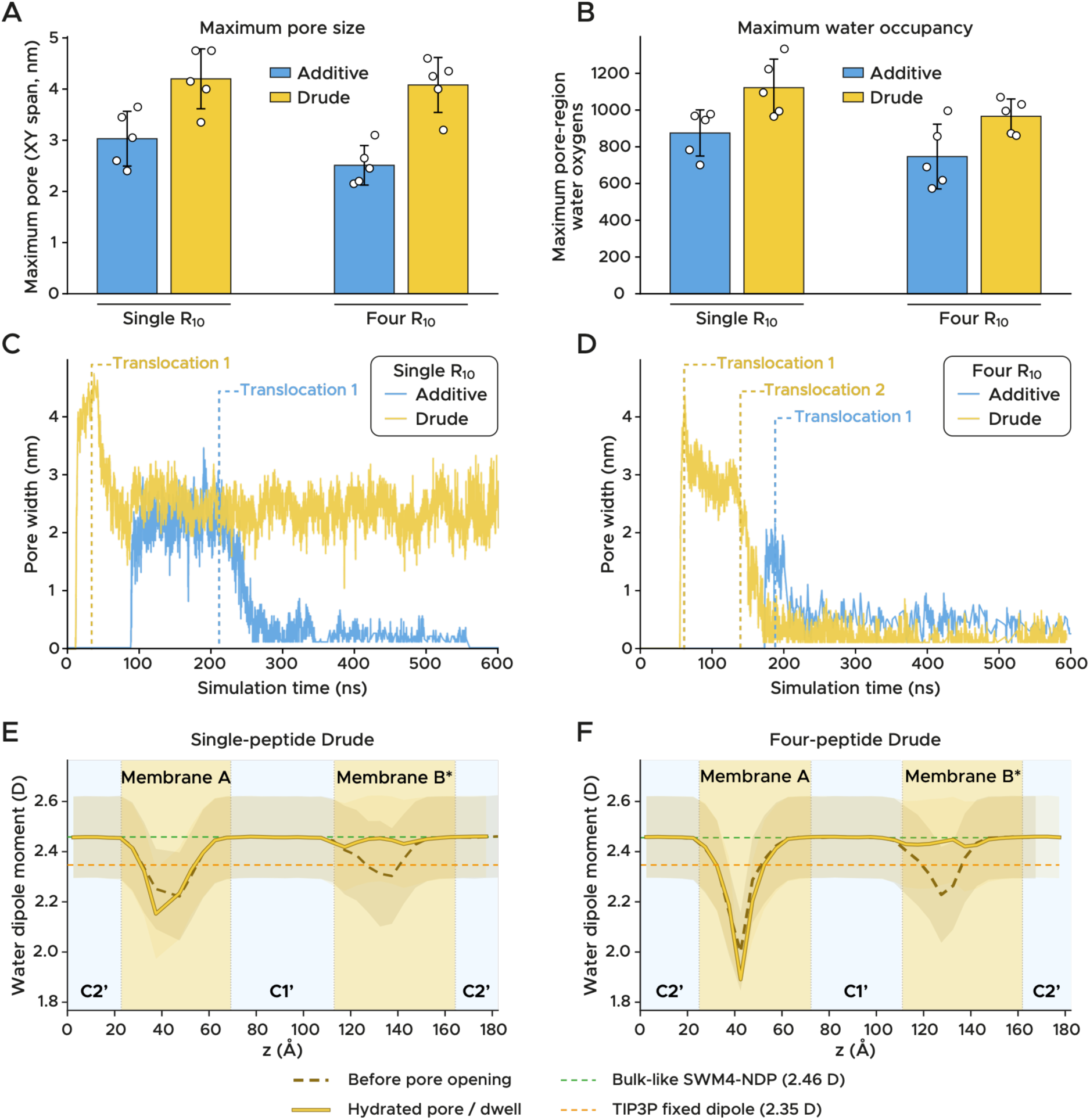
Force-field-dependent pore dimensions, water occupancy, pore evolution, and water-dipole response during R_10_-peptide translocation. **(A)** Maximum pore width (XY span) and **(B)** maximum number of water oxygens within the pore region for the single– and four-peptide systems. Bars show the mean ± standard deviation, and open circles indicate individual replicas. **(C and D)** Time evolution of the pore width for the single– and four-peptide systems, respectively. Vertical dashed lines indicate the times of the observed translocation events. **(E and F)** Time-dependent water-dipole magnitudes for the single– and four-peptide systems, respectively. The shaded regions indicate the membrane and aqueous compartments, whereas the solid and dashed curves correspond to the hydrated-pore and pre-pore-opening intervals, respectively. Horizontal reference lines indicate the corresponding bulk-water values. Blue and yellow denote the additive and Drude force fields, respectively.

Time-resolved analysis of the pore size further revealed distinct pore closure behavior following peptide translocation **(Figure 5C, D)**, likely associated with the reduction in transmembrane voltages and remaining ionic gradient after translocation, as discussed above. In a representative single-R_10_ additive trajectory, the pore diameter decreased markedly after translocation and returned toward its pre-opening baseline, consistent with pore closure. In contrast, the corresponding Drude trajectory showed only partial pore contraction, with the pore remaining open throughout the simulations **(Figure 5C).** Similarly, in the four-R_10_ additive trajectory **(Figure 5D)**, the pore contracted and subsequently closed after the first translocation event. In the corresponding Drude trajectory, the pore contracted after the first translocation and further narrowed following a second event, approaching closure **(Figure 5D and Figure S8D).** Consistent with these changes, pore water occupancy decreased from initially high levels following peptide translocation across the simulated systems and replicates **(Figure S8A-D)**.

The greater pore hydration observed in the Drude simulations prompted us to further examine the polarization response of water molecules within the membrane. Unlike the fixed-charge TIP3P model^51^, which has a constant dipole moment of approximately 2.35 D, the polarizable SWM4-NDP^52^ model allows water dipole to respond dynamically to their local electrostatic environment, with an average dipole moment of approximately 2.46 D in bulk water^26^. In the Drude simulations, water molecules within poorly hydrated membrane regions exhibited reduced dipole moments relative to bulk water, whereas increasing pore hydration shifted the dipole moment distribution toward bulk-water value **(Figure 5E, F)**. Such environment-dependent polarization is consistent with previous observations of SWM4-NDP water near charged and hydrophobic molecular interfaces.^26,53,54^ Together, these observations demonstrate that the larger aqueous pores formed in the simulations are accompanied by increased hydration and a spatially varying water polarization. Such polarization changes may modulate membrane-peptide electrostatic interactions, the solvation of charged residues, and the stability of hydrated pores, thereby potentially influencing peptide translocation kinetics. However, the specific contribution of water polarization cannot be separated from the effects of the residual transmembrane potential and other force-field-dependent interactions in the present simulations.

## Conclusion

Here, we present a new implementation of the Computational Electrophysiology (CompEL) approach in OpenMM that enables precise control of the ionic imbalance between two compartments to maintain a defined transmembrane voltage during molecular dynamics simulations, while also supporting the use of the Drude polarizable force field. Using this framework, we investigated membrane pore formation and the translocation mechanisms of single and multiple cationic polyarginine peptides, comparing conventional additive and Drude polarizable force fields. Simulations with both force fields identified the transmembrane voltage as a key driving force for transient aqueous pore formation, whereas dissipation of the voltage promoted pore closure **(Figure 6A)**. Notably, the Drude simulations captured consecutive peptide translocation events through a single aqueous pore before the transmembrane voltage was fully dissipated. These findings are consistent with our recent experimental and computational studies of cell-surface-anchored cell-penetrating peptides (CPPs), which suggest that the local accumulation of CPPs at membrane nucleation sites facilitates transient pore formation, enabling the subsequent direct translocation of CPP cargo through these pores at nucleation zone.^15^

**Figure 6.**
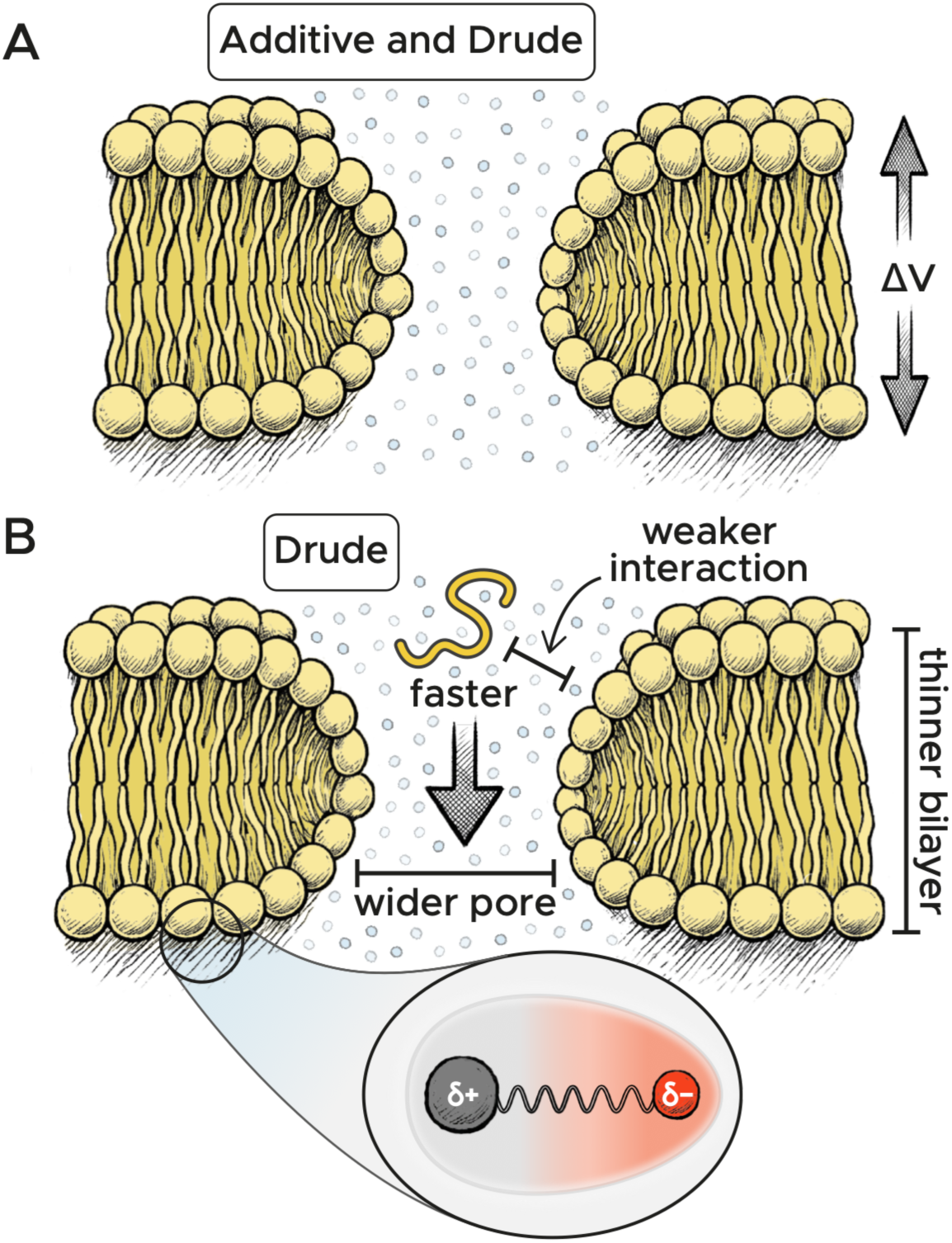
Schematic of voltage-driven pore formation and R₁₀ translocation in additive and Drude simulations. **(A)** Transmembrane potential (ΔV) is critical in membrane pore formation observed in both force-field models. **(B)** Drude simulations exhibit a thinner bilayer, a wider pore, weaker peptide–lipid interactions, and faster peptide translocation under transmembrane potential. The inset illustrates electronic polarization at polarizable atomic sites through the displacement of a negatively charged Drude particle relative to its parent atom.

Importantly, compared with the additive simulations, the Drude simulations revealed substantially faster peptide translocation kinetics, enabling more efficient sampling of complete translocation events despite their higher computational cost. Furthermore, the Drude simulations exhibited wider hydrated membrane pores **(Figure 6B)**. These differences may arise from several factors, including the distinct ion imbalances required to establish comparable transmembrane potentials with the two force fields, differences in peptide–membrane interactions, and the explicit treatment of water polarization within the pores in the Drude simulations. Together, these findings highlight the importance of accounting for electronic polarization when modeling the membrane translocation of highly charged peptides and suggest that polarizable force fields can provide a more detailed description of the underlying molecular mechanisms.

Beyond these mechanistic insights, our OpenMM CompEL implementation provides a versatile computational framework for investigating the membrane translocation mechanisms of other intracellular delivery systems. In particular, it opens new opportunities to systematically explore how membrane lipid composition, membrane complexity, and CPP sequence and structural properties influence pore formation and translocation efficiency. Such mechanistic insights may ultimately facilitate the rational design and optimization of CPP-based delivery systems.

## Methods

### 1 Model Building and force-field parameters

#### 1.1 System construction and force-field parameters

Atomistic MD simulations were performed in a double-bilayer simulation box comprising two bilayers of 1-palmitoyl-2-oleoyl-sn-glycero-3-phosphocholine (POPC), separating two aqueous compartments **(Figure 1A<u>, B</u>).** The systems contained either one or four deca-arginine (R_10_) peptides. In the four-peptide systems, the peptides were initially separated from one another by approximately 20 Å in the same compartment, while all peptides were positioned approximately 10 Å from the bilayer surface in both the single– and four-peptide systems. The initial simulation box dimensions were 10.1 × 10.1 × 19.3 nm³. Five independent replicas were generated for each combination of peptide number (one or four) and force field (additive or polarizable), giving 20 production trajectories in total.

The transmembrane potential was established using the Computational Electrophysiology (CompEL) approach, in which an ionic charge imbalance is maintained between the two aqueous compartments^34,35^. Preliminary screening was performed by varying the simulation box size, ion concentration and ionic imbalance to identify conditions yielding a targeted transmembrane potential of approximately 2.0 V (**Figure 1C and Table S2A-D**), which we recently demonstrated to induce stable pore formation in simulations using an additive force field.^15^ For the final production runs, the initial box dimensions were kept identical across systems, whereas the ionic imbalance was selected separately for each peptide number and force field (**Table S2E**). The single– and four-R_10_ systems required different ionic imbalances to establish comparable transmembrane potential, as the additional positively charged peptides and their associated counterions altered the net charge distribution between the aqueous compartments. In addition, at a given ionic imbalance, simulations with the Drude polarizable force field yielded lower transmembrane potentials than those employing the additive force field. This difference may arise, at least in part, from the altered dielectric response of the system due to the explicit treatment of electronic polarization. Within the framework of a parallel-plate capacitor model, the transmembrane potential is determined not only by the charge separation across the membrane but also by the membrane geometry and its effective dielectric permittivity:

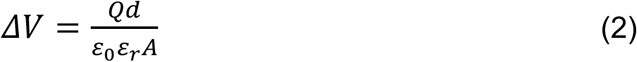

where *ΔV* is the potential difference across the model bilayer, *Q* the signed charge on one plate of the equivalent capacitor, *d* the effective bilayer thickness, *A* the projected area of the bilayer, *ε*_0_ the vacuum permittivity, and *ε_r_* the dimensionless effective relative permittivity of the bilayer. The reported transmembrane potentials were calculated from the simulated charge distributions using the Poisson’s equation discussed in Section 3.1. At fixed charge and geometry, the higher *ε_r_* in the Drude model would reduce the magnitude of *ΔV*. Unlike additive force fields, the Drude model explicitly accounts for induced electronic polarization, allowing lipid and water molecules to respond to local electric fields.^26,27^ Previous studies have demonstrated that electronic polarization significantly influences membrane electrostatics and the dielectric response of the low-polarity membrane interior.^28–30,55,56^ Accordingly, the ionic imbalance was adjusted independently for each system to achieve a transmembrane potential of approximately 2.0–2.2 V (**Figure S5**). Final system compositions, imposed ionic imbalances, and screening results are summarized in **Table S1 and Table S2**.

The additive systems were described using CHARMM36m parameters for R_10_,^24^ CHARMM36 parameters for POPC^48^, and CHARMM-modified TIP3P water^51^ with compatible ion parameters^57^. The polarizable systems used the CHARMM Drude 2023a parameter set for proteins^58^ and lipids^29^ together with the SWM4-NDP polarizable water model^52^. In the Drude representation, electronic polarization is captured by auxiliary charged particles attached to polarizable atomic sites.^26,27^

#### 1.2 Molecular dynamics simulation protocol

All production run were carried out in OpenMM (v8.2)^38^ with three-dimensional periodic boundary conditions. Long-range electrostatics were treated using particle-mesh Ewald summation^59^ with a real-space cutoff of 1.2 nm. Lennard–Jones interactions were switched between 1.0 and 1.2 nm, and CHARMM-specific NBFIX interactions generated from the parameter files were evaluated using the same cutoff and switching distances. The temperature was maintained at 303.15 K and the pressure at 1 bar. Pressure coupling used the OpenMM Monte Carlo membrane barostat ^38,60^, with coupled scaling in the membrane plane, independent scaling normal to the membrane and zero applied surface tension.

For additive systems, energy minimization was followed by thermal equilibration under NPT and NVT conditions before NPT production. Additive trajectories were propagated using a Verlet integrator with a 2-fs time step and an Andersen thermostat^61^ (collision frequency 1 ps⁻¹). Because the initially highly charged Drude configurations were unstable during GPU-based OpenMM minimization, a short CPU-based minimization was first performed in NAMD^62^, followed by equilibration and production in OpenMM. Drude trajectories used a 1-fs time step and a dual-temperature Drude Langevin integrator.^37,38^ Physical atoms were coupled to 303.15 K (friction coefficient 1 ps⁻¹), while the relative Drude degrees of freedom were coupled to 1 K (friction coefficient 20 ps⁻¹), and the maximum Drude displacement was restricted to 0.02 nm. Systems underwent 1 ns of equilibration before 600 ns production trajectories were collected for each replica. No, spatially uniform external electric field was applied during production.

### 2. Development of a CompEL code for Drude polarizable force fields

#### 2.1 Technical implementation in OpenMM

The Computational Electrophysiology (CompEL) method enables the generation and maintenance of a transmembrane potential by imposing a defined ionic imbalance across membrane compartments.^34,35^ If the ion balance deviates from the target populations, an ion is exchanged with a water molecule from the opposite compartment to restore the prescribed imbalance.^34,35^ The original CompEL method was introduced by Kutzner et al. ^35^ and is implemented in GROMACS for simulations using additive force fields.^34,63^ However, GROMACS does not support CompEL simulations with Drude oscillator particles, so the existing implementation cannot be used for polarizable force fields. To overcome this limitation, we developed here a corresponding CompEL implementation in OpenMM. OpenMM runs efficiently on GPU hardware and natively supports Drude oscillator dynamics.^37,38^ Our implementation supports both additive and Drude polarizable force fields within a unified framework. To our knowledge, this is the first CompEL implementation that supports both force field types within the same simulation package. Our controller follows the core principles of the original protocol.^35^ It monitors the ion counts in each compartment every 100 simulation steps, consistent with the commonly recommended checking frequency used in GROMACS. Rather than relying on instantaneous ion counts, the controller calculates a running average of the deviation from the target ion count over the last 5 checks for cations and the last 3 checks for anions. GROMACS applies the same principle through its coupl-steps setting. An ion swap is triggered when the averaged deviation reaches one ion (τ=1), corresponding to the default tolerance threshold used in GROMACS. To further improve the stability of the simulations, we introduced two additional conditions beyond the original protocol. First, the ion count deviation must remain in the same direction for two consecutive checks before a swap is triggered, preventing unnecessary swaps caused by ions diffusing near compartment boundaries. Second, following each swap, a waiting period of 200 simulations steps for cations or 500 steps for anions is imposed before another swap of the same ion species is permitted. These modifications together improve the stability of the CompEL simulations without requiring an additional minimization step after each ion swap.

Extending the controller to the Drude polarizable force field required additional handling of polarizable particles. Each Drude ion carries a small auxiliary shell particle attached to its core, for which we established a mapping between each ion and its corresponding shell particle using OpenMM’s internal Drude force definitions. During each swap, the ion core and its shell particle were displaced together by the same distance and direction, preserving their relative positions while only changing their absolute coordinates. We applied the same procedure to the shell and lone-pair particles of the SWM4-NDP water model during water swaps. Since the lone-pair positions in this water model are determined by the positions of the surrounding atoms rather than propagated independently, they were recalculated immediately after each swap. Apart from these force-field-specific particle-handling procedures, the CompEL algorithm, including the compartment definitions, the implementation of ion and water swap, as well as the cooldown period, remains identical for both force fields.

#### 2.2 Application to the double-bilayer system

In the present study, the OpenMM CompEL controller was employed in simulations using both additive and polarizable force fields. In the original GROMACS protocol, a single set of boundaries is used for both ion counting and swapping, typically defined by an index group placed at the center of the ion channel of interest.^34,35^ To simulate peptide translocation across the membrane in the present study, we implemented separate boundary definitions for ion counting and swapping. Specifically, we identified the four phosphate leaflet peaks of the two membranes, denoted P1-P4, and determined the corresponding membrane midplanes P12 and P34. Based on these positions, two sets of boundaries were defined: C1 and C2 for ion counting, and C1′ and C2′ for selecting ions and water for swapping **(Figure 1B)**. All boundary positions were dynamically recalculated at every check based on the instantaneous phosphate positions, thereby accounting for membrane drift throughout the simulations. The ion-counting boundaries C1 and C2 were positioned at the membrane midplanes, within the hydrophobic core of each membrane, where ions cannot readily penetrate in the absence of a membrane pore. In contrast, the swapping boundaries C1′ and C2′ were defined to facilitate the selection of ions and water molecules from the bulk aqueous compartments. Within each compartment, the ions and water molecules located furthest from the respective boundaries were selected for swapping, following the same selection criterion as in the original GROMACS protocol.^34,35^

#### 2.3 Validation

To verify that the CompEL controller maintained the required ionic imbalance throughout the simulations, two independent approaches were used. First, a custom Python 3 script was developed using MDAnalysis (v2.7.0)^64,65^ and SciPy (v1.13.1)^66^ to independently count the ions in each aqueous compartment from the output trajectories. The boundaries of the two aqueous compartments were identified using the same CompEL-style approach based on four phosphorus density peaks. The numbers of cations and anions in each compartment were then determined and used to calculate the ionic imbalance. This analysis was performed independently of the CompEL controller, without relying on its recorded ion counts or compartment assignments. Second, the ionic imbalance was calculated directly from the output files generated by the CompEL controller. The independent trajectory-based analysis thus provides an unbiased assessment of the ionic imbalance and served to validate the newly developed CompEL implementation in OpenMM. Agreement between the two approaches was assessed by comparing the average ionic imbalance for each replica and its fluctuations throughout each trajectory. The code, along with example input files and instructions for use will be made publicly available on **GitHub** upon publication of this article. In the present study, the controller was implemented and validated for the double-membrane peptide translocation setup.

### 3. Trajectory Analysis

#### 3.1 Transmembrane potential calculation

Electrostatic potential profiles along the membrane normal z were reconstructed from the explicit charge distribution using a custom Python implementation of the one-dimensional Poisson equation under periodic boundary conditions.^67^ For each analyzed frame, the partial charges including Drude sites in polarizable systems were assigned to 400 equally spaced bins along the z-axis and normalized by instantaneous bin volume to obtain the charge density ρ(z). After subtracting the mean charge density to remove residual numerical offsets, the charge density profile was averaged over the selected frames. The electrostatic potential was then obtained by solving Poisson’s equation (3) in Fourier space:

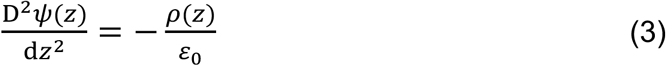

where *ψ*(*z*) represents the electrostatic potential along the membrane normal, ρ is the corresponding charge density, and ε₀ is the vacuum permittivity. The zero-frequency Fourier mode was set to zero and no additional continuum dielectric constant was applied.^67^ The transmembrane potential was calculated as the difference between the average electrostatic potentials of the two aqueous compartments. To calculate the net potential difference across these compartments the bulk-water regions were defined using the same phosphorus density peaks of the four POPC leaflets. Since one compartment extends across the periodic boundary, the potentials from its two outer water regions were averaged. The absolute values of the calculated potentials were used to compare the different ionic-imbalance conditions, and the same procedure was applied to calculate potential profiles over selected time intervals.

#### 3.2 Water-pore detection and pore size analysis

Water pores were analyzed separately in each bilayer using periodic boundary conditions in all three directions. In each frame, the membrane core was bounded by planes placed 5 Å inward from the two leaflet phosphorus density peaks and divided into slices approximately 2 Å thick along the membrane normal. The lateral pore center was tracked using Gaussian-smoothed two-dimensional maps of water oxygen density in the central part of the membrane core. Because the pore cross-sections were irregular, we characterized pore size using two measures, XY span and clearance diameter. In XY span, for each membrane slice, we measured the full extent of the connected, water-associated pore region along the x– and y-axes of a pore-centered grid with 1 Å spacing. We identified the smallest positive x– and y-spans independently across the slices and took their arithmetic mean as the XY span for that frame. The two spans capture the pore’s extent along the fixed lateral axes and can differ when the opening is elongated. In the clearance diameter approach, in each slice, we evaluated grid points spaced 2 Å apart within 12 Å of the tracked pore center. At each point, we calculated the distances to the eight nearest lipid heavy atoms and subtracted each atom’s van der Waals radius from its distance. The smallest of these eight surface clearances gave the local radius estimate. We selected the largest local radius in each slice, which estimates the largest circle that fits locally under the clearance criterion. The smallest of these slice radii defined the bottleneck radius, and twice this value gave the clearance diameter. Water occupancy was measured by counting water oxygen atoms within a 28 Å-radius cylinder centered on the pore and spanning the membrane core. Counts were obtained for the full cylinder and for individual slices. For each replica, we calculated the mean, maximum, and minimum of the XY span, clearance diameter, and water occupancy.

#### 3.3 Arginine–phosphate interactions and water dipole moment analysis

Arginine–lipid interactions were examined using radial distribution functions (RDFs), g(r), between the guanidinium nitrogen atoms (NE, NH1 and NH2) of R_10_ and the phosphorus atoms of POPC, applying minimum image periodic boundary conditions. Only replicas displaying completed peptide translocation were included, with the analysis window extending from initial pore opening to complete translocation. RDFs were evaluated over 2–12 Å using 200 equally spaced bins. For each bin, we calculated *g*(*r*) by dividing the observed number of nitrogen–phosphorus pairs by the number expected for a uniform distribution of POPC phosphorus atoms throughout the simulation box. RDFs were first calculated for each replica and then averaged for each force field, with standard deviations determined across all replicas. The effective interaction profile was calculated from the average RDF for each force field using the Boltzmann relation^68^ equation (4),

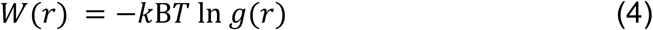

where *W(r)* is the effective interaction profile, *r* the interatomic separation, *k*_B_ the Boltzmann constant, *T* the absolute temperature (303.15 K), *g(r)* is radial distribution function averaged for each force field, and ln denotes the natural logarithm. Water dipole magnitudes were evaluated from eq. (5),^26,52^

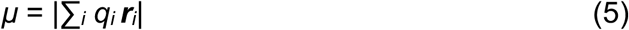

where *μ* is the dipole moment magnitude, *i* indexes all charged sites in a water molecule, *q_i_* is the partial charge at site *i* and *r_i_* is its position vector of site *i* relative to a common origin for that molecule. The magnitude was converted to Debye using 1 eÅ = 4.803 D. For the SWM4-NDP water model, Drude charged sites were included in the dipole moment calculation.^52^ Only replicas showing complete peptide translocation were analyzed. For each replica, water dipole moments were evaluated over two periods: (i) before pore opening and (ii) from pore opening to complete peptide translocation, with equal time intervals from each period. Dipole moments were averaged in 5 Å bins along the z-axis, excluding bins with fewer than five water molecules.

## Author Contributions

S.S. implemented the computational workflow and collected the data. All authors contributed to the analysis of the data. S.S and B.v.R. prepared the figures. S.S and H.S. wrote the manuscript with the input from all authors.

## Conflicts of interest

The authors declare no conflict of interests.

## Supporting Information

The Supporting Information contains Supplementary Figures S1–S9 and Tables S1–S2, covering replica-resolved ionic imbalance and translocation timing, electrostatic potential profiles, membrane structural properties, voltage screening, pore size and water occupancy, pore-shape evolution, and finalized system composition and charge balance.

## Acknowledgments

The project is funded by the Leibniz-Forschungsinsitut für Molekulare Pharmakologie. H.S. acknowledges financial support from the Deutsche Forschungsgemeinschaft (DFG): RTG2473 ‘‘Bioactive Peptides’’ (project-ID 392923329). The MD simulations were performed with resources provided by the Erlangen National High-Performance Computing Center (NHR@FAU). We thank Dr. Caspar J. Schattenberg for independently checking and testing the CompEL script and Prof. Sairam Swaroop Mallajosyula and Ripan Halder at the Indian Institute of Technology Gandhinagar, India, for their contributions to the initial development of the OpenMM script for simulations with the Drude polarizable force field.

## Code availability

The code used to implement computational electrophysiology (CompEL) simulations in OpenMM with the Drude polarizable force field will be made publicly available on **GitHub** upon publication of this article.

## Data availability

The molecular dynamics (MD) simulation datasets generated in this study will be made publicly available on **Zenodo** upon publication of this article.

## Notes

### Competing Interest Statement

The authors have declared no competing interest.

