## Supplementary Information for "Computational Electrophysiology with Drude Polarizable Force Fields Reveals Distinct Membrane Translocation Dynamics of Arginine-Rich Peptides"

[a]Research Unit of Structural Chemistry & Computational Biophysics, Leibniz-Forschungsinstitut für Molekulare Pharmakologie (FMP), Berlin 13125, Germany.

[b]Institute of Chemistry, Structural Chemical Biology and Cheminformatics, Technical University of Berlin, Berlin 10623, Germany

*corresponding authors: HSun@fmp-berlin.de

### Contents

#### Supplementary figures



**S1** Replica-level comparison of the trajectory recount of the ionic imbalance [03]

**S2** Averaged electrostatic potential profiles before and after R10 translocation [04]

**S3** Membrane structural properties R10 translocation [05-06]

**S4** Replica-level timing of pore formation and R10 translocation [07]

**S5** Transmembrane potential magnitudes from preliminary voltage screening [08]

**S6** Timing of the translocation events in the four-peptide Drude system [09-10]

**S7** Summary statistics for pore size and water occupancy [11-12]

**S8** Replica-resolved time evolution of pore size and water occupancy [13-16]

**S9** Evolution of pore shape in the lipid bilayer [17]



#### Supplementary tables



**Table S1** Compartment ion populations and charge balances of finalized systems [18]

**Table S2** Preliminary screening of transmembrane potentials and finalized system composition [19-20]

### Supplementary figures

**Figure S1. Replica-level comparison of the CompEL controller output and independent trajectory recount of the ionic imbalance.**

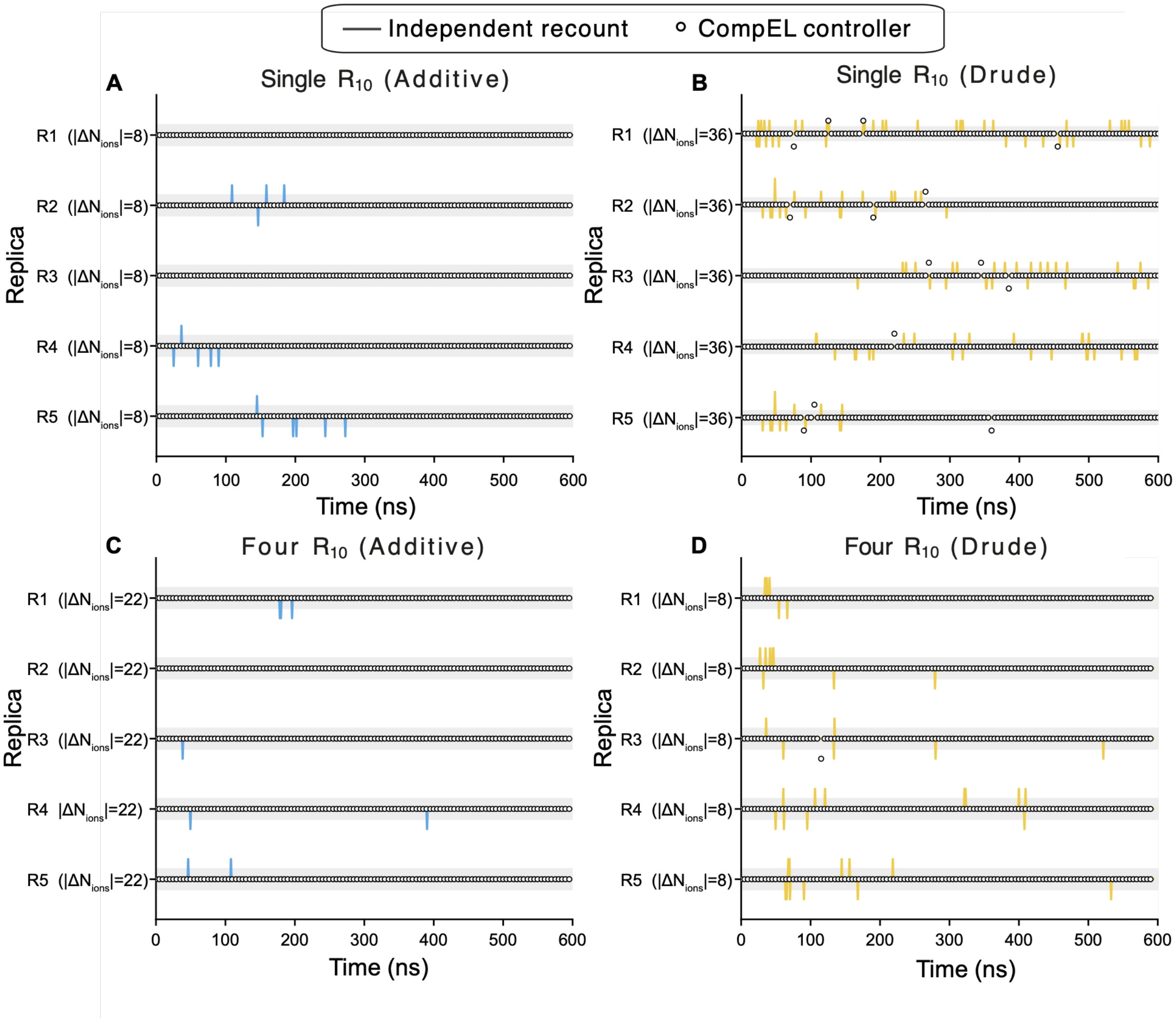


Panels show the single-$R_{10}$ additive (A), single-$R_{10}$ Drude (B), four-$R_{10}$ additive (C), and four-$R_{10}$ Drude (D) systems. Each row shows one of five replicas (R1–R5) over the 600 ns simulation window. Solid traces show the independent trajectory recount, and open circles show the CompEL controller output. Values in parentheses give the target ionic imbalance magnitude, ($|\Delta N_{ions}|$), for each replica. Upward and downward excursions indicate values above and below the target, respectively.

**Figure S2. Replica-averaged electrostatic potential profiles before and after $R_{10}$ translocation.**

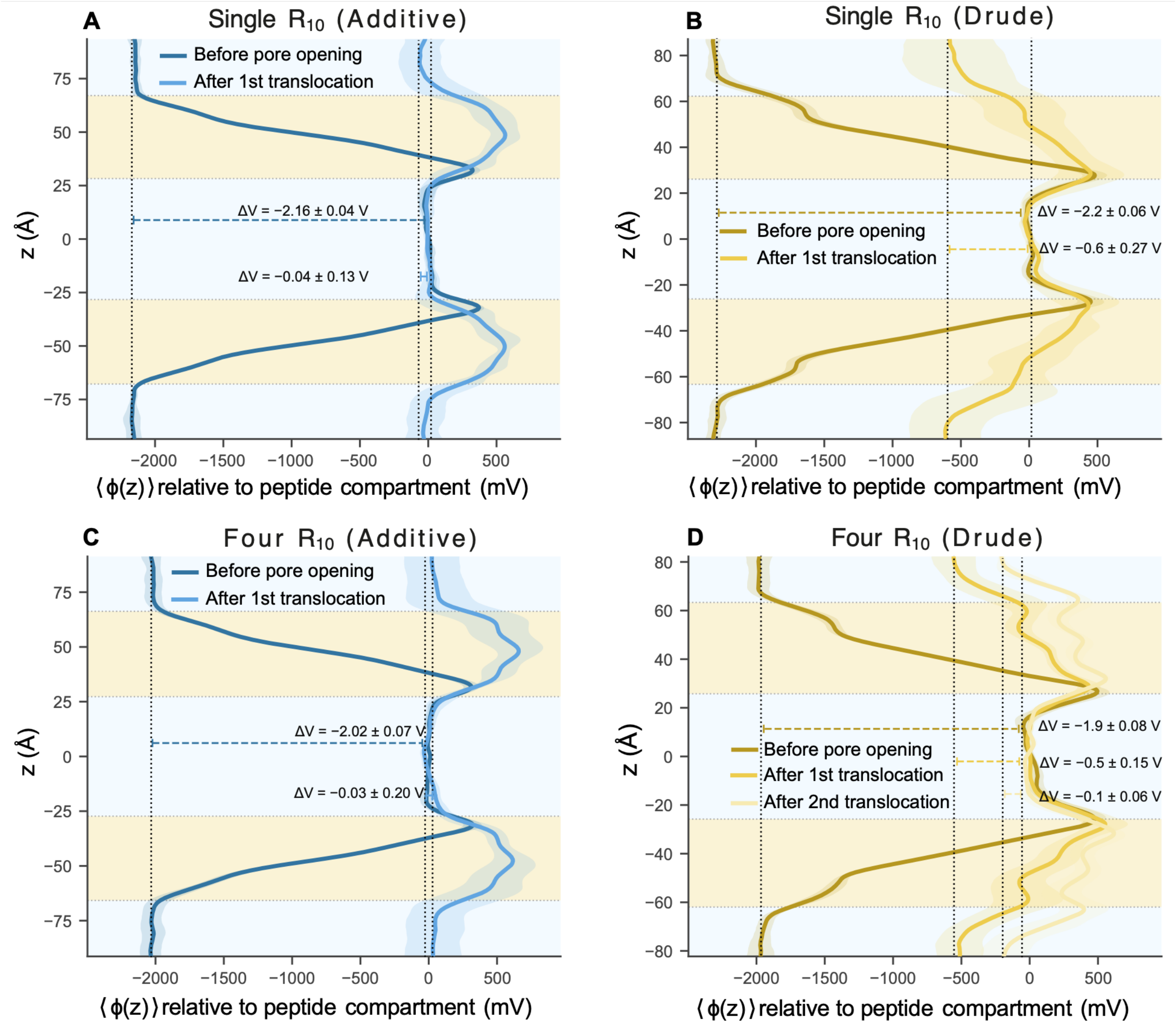


Panels (A) and (B) show single-peptide additive and Drude systems, respectively; panels (C) and (D) show four-peptide additive and Drude systems. Solid curves show the mean electrostatic potential profile across replicas, and shaded regions indicate ±1 standard deviation (SD). Dashed vertical lines mark the compartment potentials used to calculate the transmembrane potential difference, ($\Delta V = \phi\{C2\} - \phi\{C1\}$); the corresponding ($\Delta V$) values are annotated for each stage. For the four-peptide Drude system, the second-translocation profile is also shown.

### Figure S3. Membrane structural properties before and during $R_{10}$ translocation.

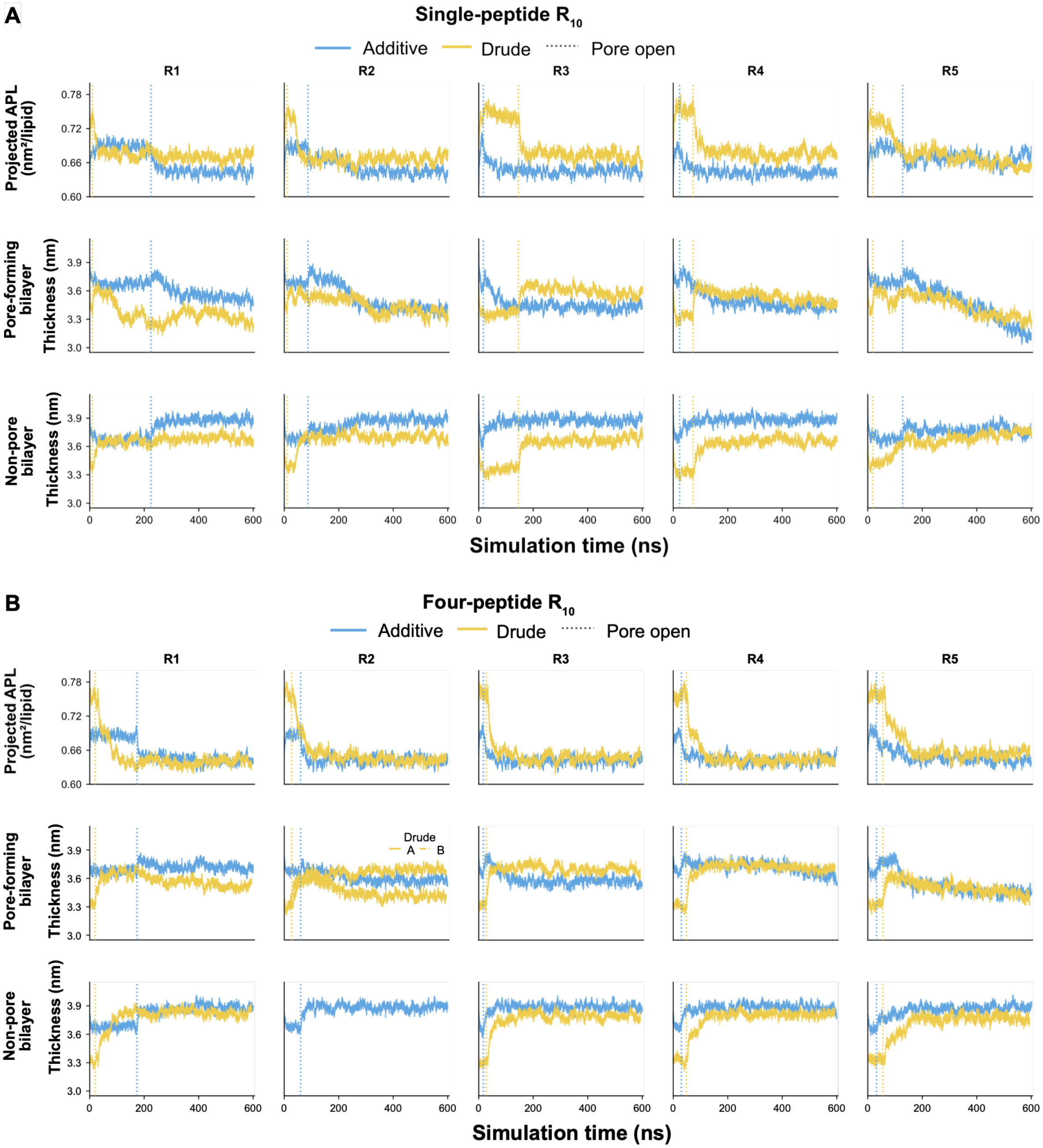


Time evolution of the projected area per lipid (APL), pore-forming bilayer thickness, and non-pore bilayer thickness for replicas R1–R5 of the single-peptide (A) and four-peptide (B) systems. Additive and Drude results are shown in blue and yellow, respectively. Projected APL was calculated from the shared lateral box area divided by the number of lipids per leaflet. Dotted vertical lines mark the annotated pore-opening times for each force field. In replica R2 of the four-peptide Drude system, pores formed in both bilayers. Thus, the thickness profiles of bilayers A and B are shown separately in the pore-forming bilayer row, and no corresponding Drude profiles is shown in the non-pore-forming bilyer row.

**Figure S4. Temporal progression of pore formation, peptide translocation, and pore closure across five simulation replicas.**

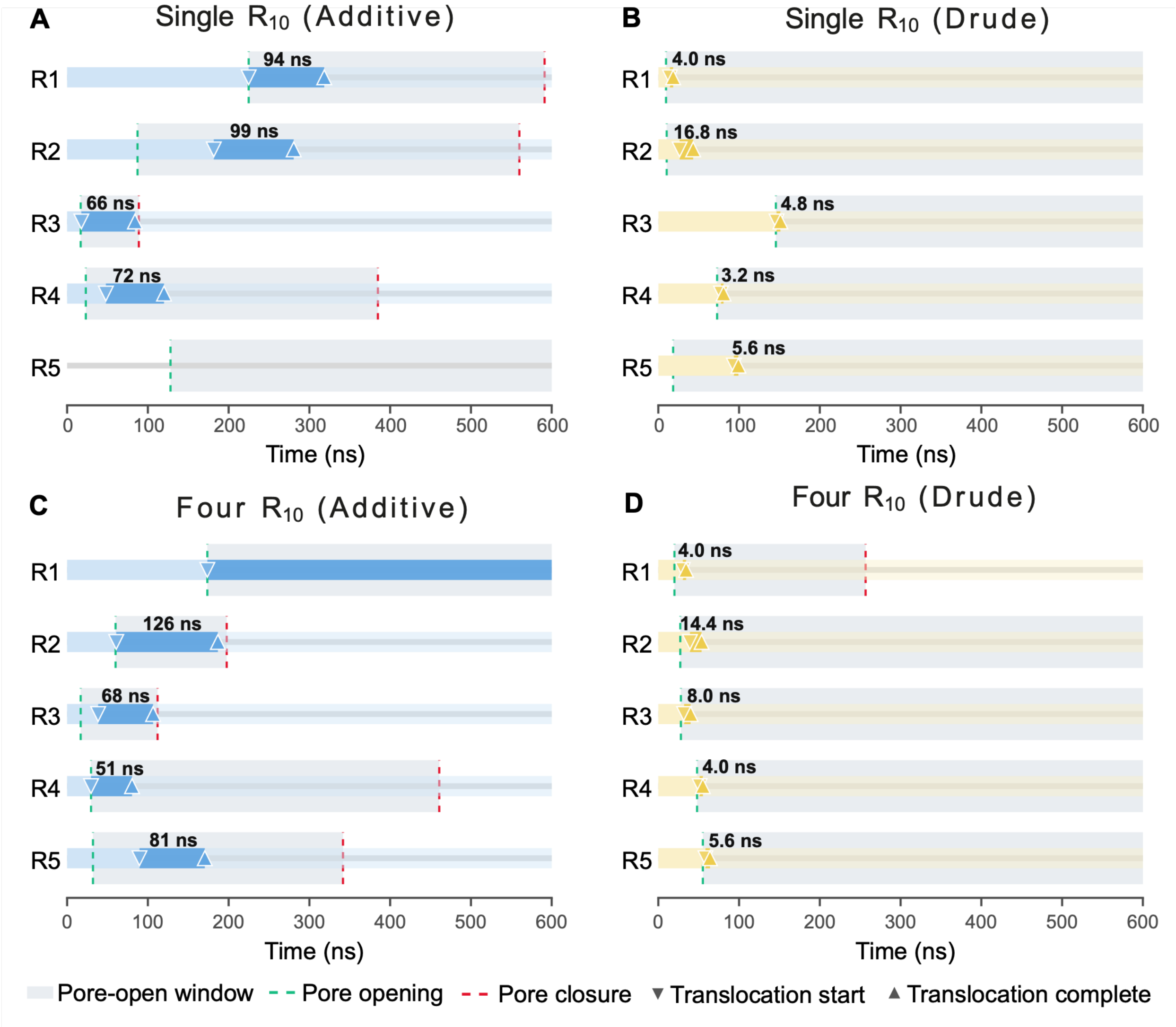


Panels A and B show single-peptide $R_{10}$ simulations using the additive and Drude polarizable force fields, respectively, whereas panels C and D show four-peptide $R_{10}$ simulations with additive and Drude polarizable force fields. Shaded regions indicate period which membrane pores remain open, with dashed lines marking pore opening and closure. Downward- and upward-pointing triangles indicate the onset and completion of peptide translocation, respectively, with the corresponding translocation durations indicated.

**Figure S5. Applied transmembrane potentials in single- and four-$R_{10}$ peptide systems.**

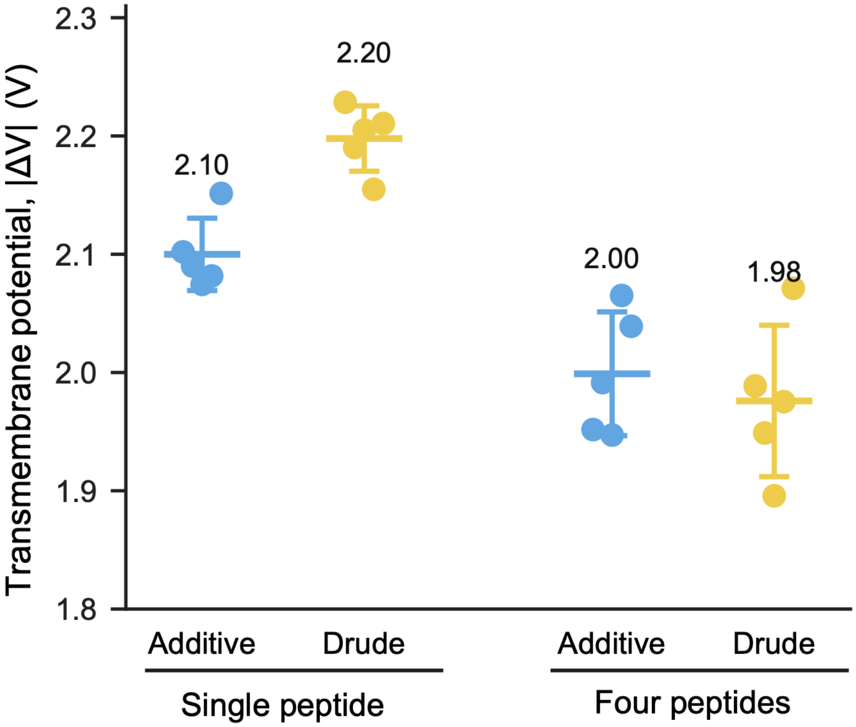


Each data point represents the mean transmembrane potential ($|\Delta V|$) calculated over the initial 0–8 ns of an individual simulation replica, prior to pore formation. Horizontal lines and error bars indicate the mean and standard deviation, respectively, across five independent replicas for each system. Data with additive and Drude polarizable force fields are shown in blue and yellow, respectively.

**Figure S6. Temporal characteristics of the first and second $R_{10}$ translocation events in the four-peptide Drude system across five replicas.**

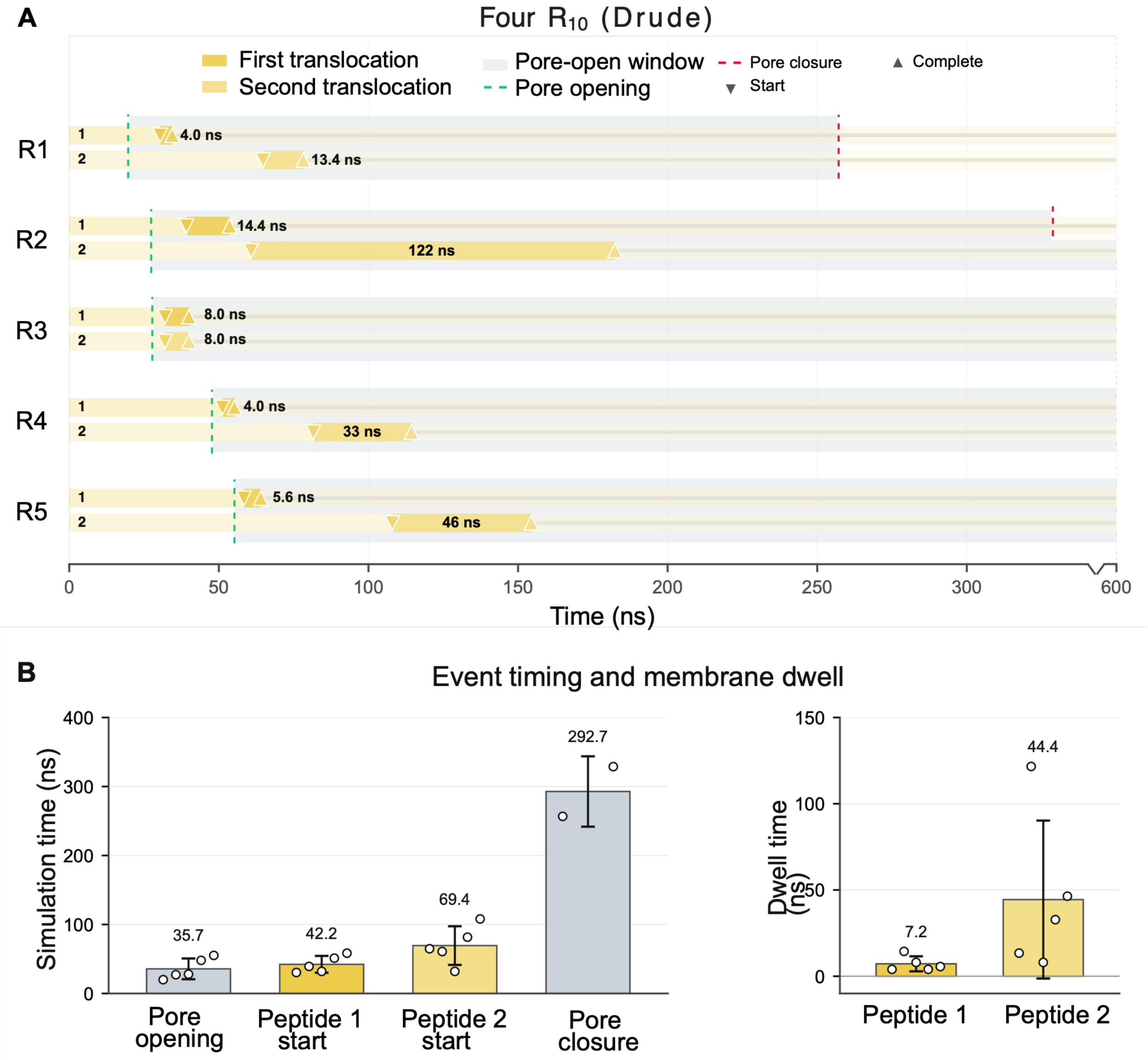



Panel (A) Timelines of individual replocas (R1–R5), with tracks 1 and 2 representing the first and second translocation events, respectively. Shaded regions indicate the intervals during which pores remained open, and dashed vertical lines mark pore opening and closure, where observed. Downward and upward triangles indicate translocation start and completion, respectively, where the corresponding translocation durations are given. (B) Summary of the simulation times at pore opening, the start of each translocation event, and pore closure (left), together with the membrane transit times of the first and second peptides (right). Bars and error bars indicate the mean ± SD, while open circles show individual replica values.

**Figure S7 Pore size and water occupancy in the single- and four-$R_{10}$ peptide systems.**

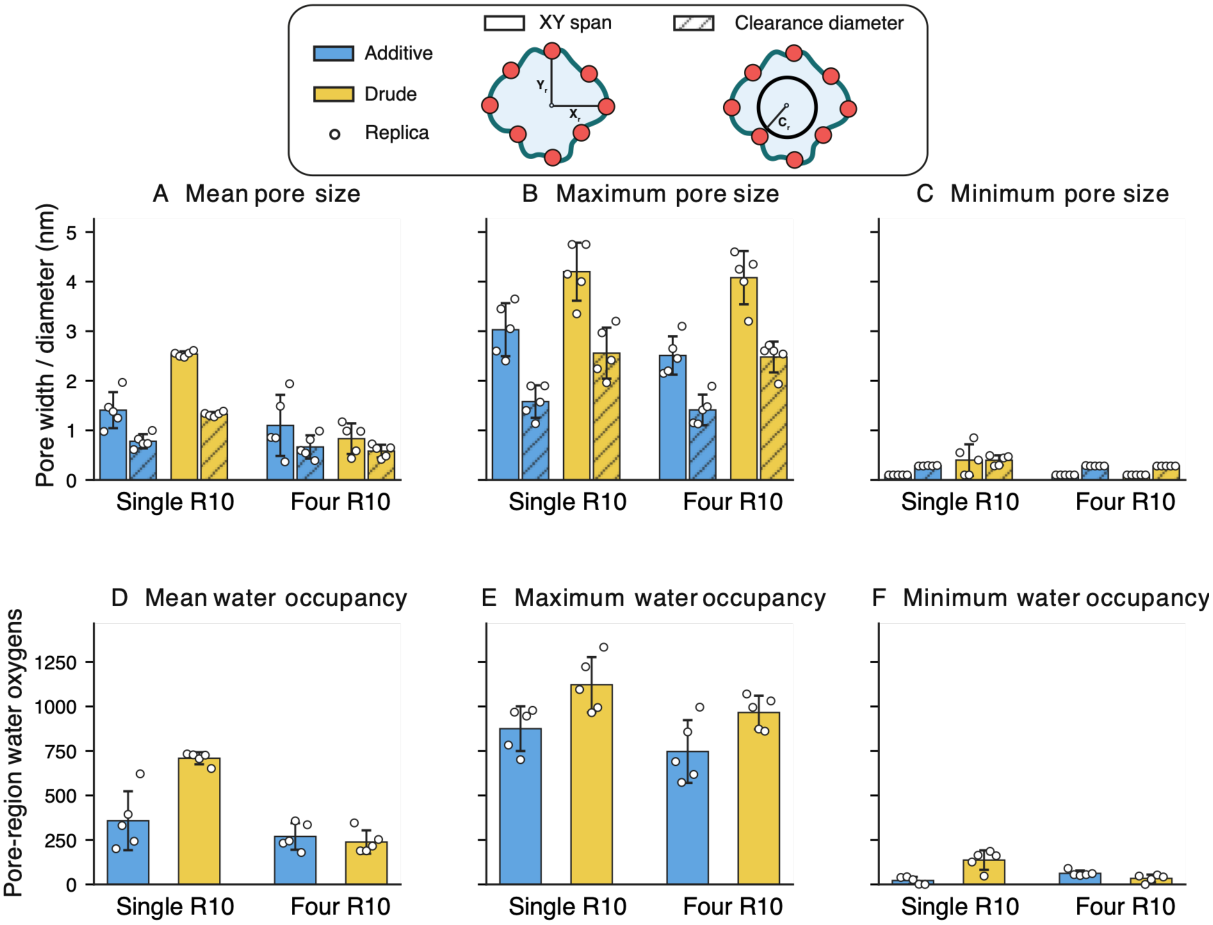


Schematics illustrate the two geometric measures used to characterize pore size: the XY span, defined from the lateral extents of the pore along the X and Y directions, and the clearance radius, ($C_r$), whose corresponding diameter is ($2C_r$). Red circles represent lipid atoms surrounding the irregular shaped pore. (A–C) Mean, maximum, and minimum pore sizes, respectively, calculated using the XY span (solid bars) and clearance diameter (hatched bars) for identical membrane–frame pairs. (D–F) Mean, maximum, and minimum water occupancy, respectively, measured as the number of water oxygen atoms within the pore region. Results obtained with the additive and Drude force fields are shown in blue and yellow, respectively. Open circles indicate the averaged data points calculated for each replica, while bars and error bars show the mean ± SD across five replicas per condition.

**Figure 8 Time evolution of pore size and water occupancy in the single- and four-$R_{10}$ simulations.**

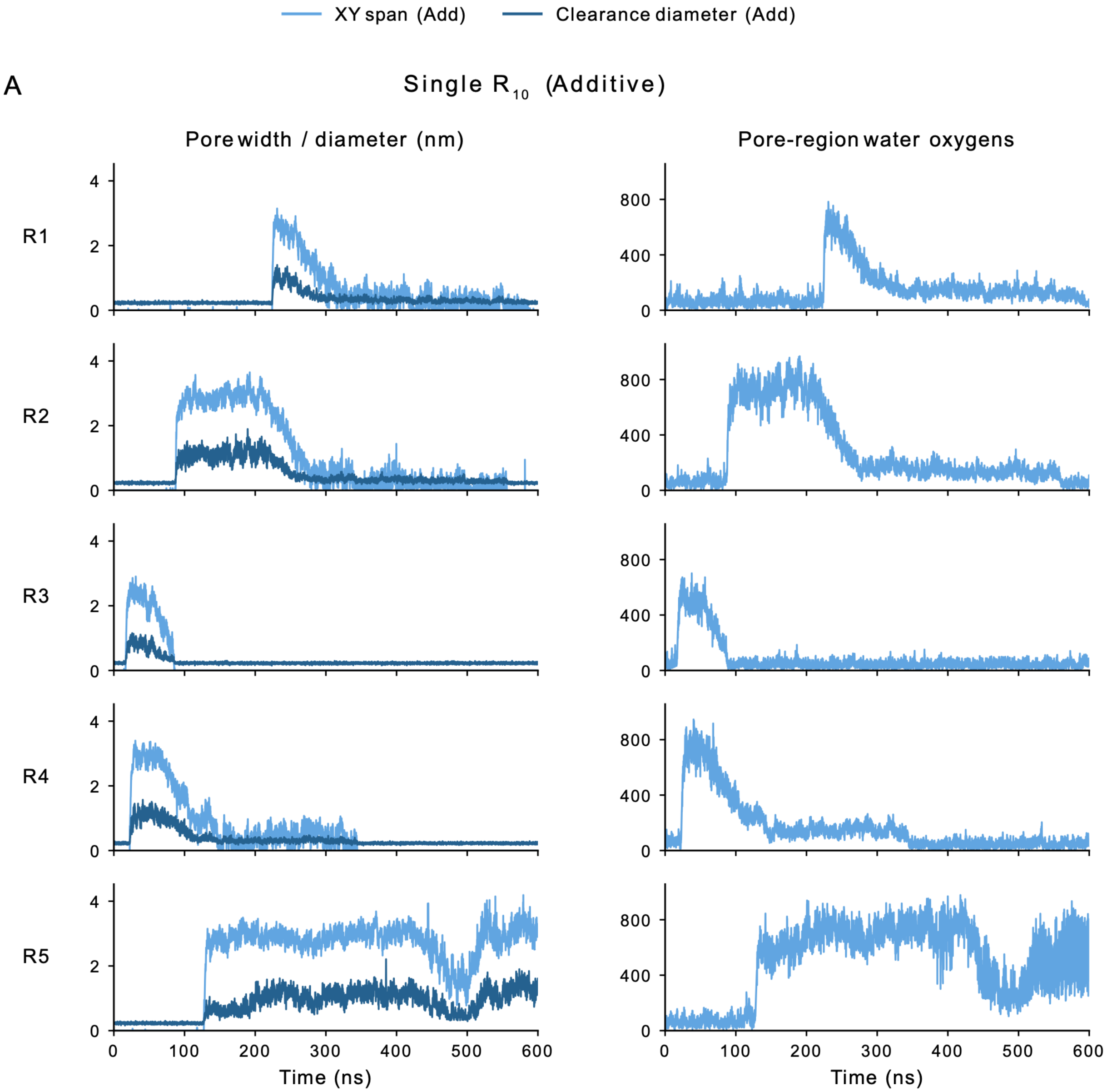

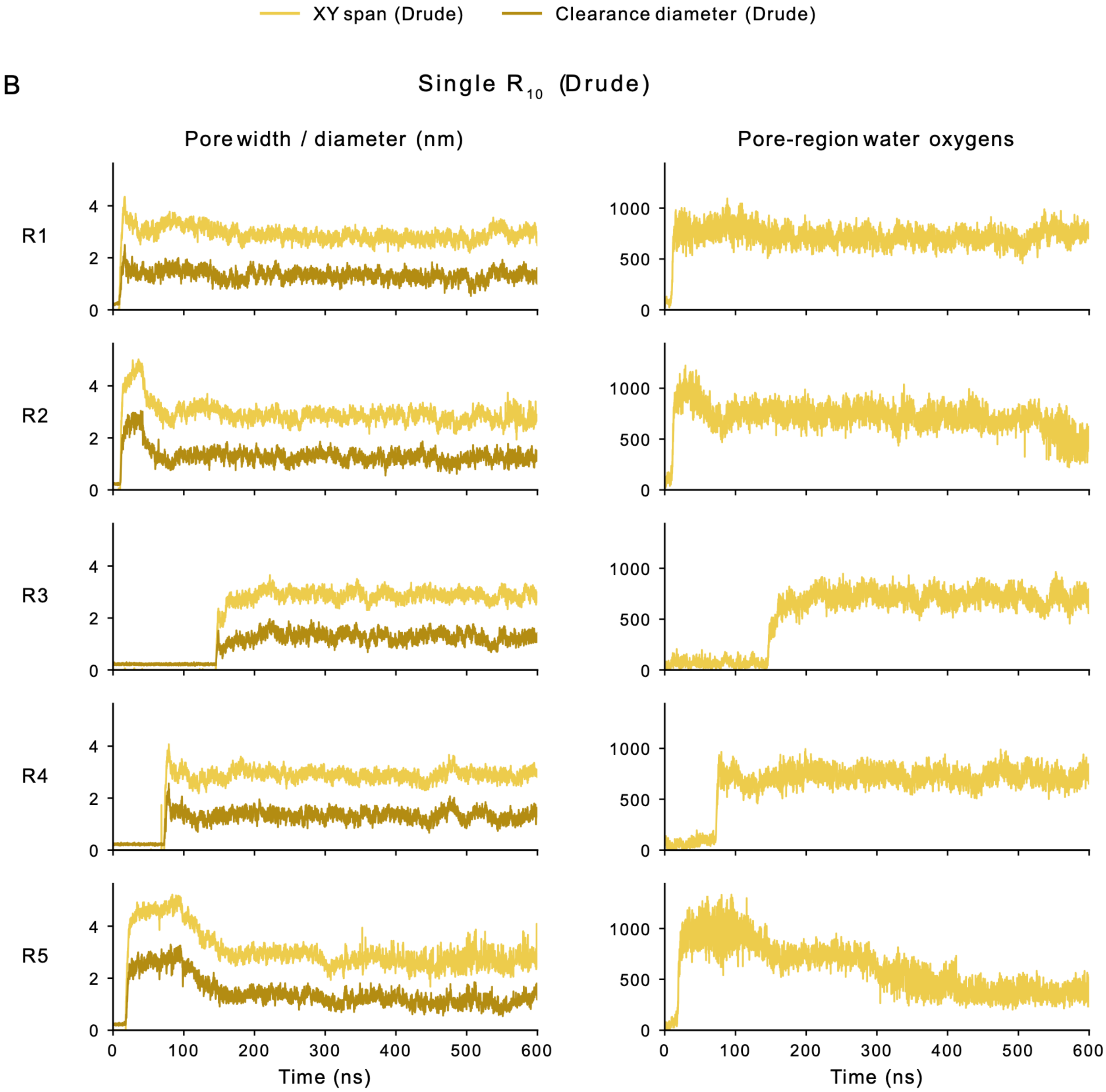

XY span (Drude)
Clearance diameter (Drude)
B
Single $R_{10}$ (Drude)
Pore width / diameter (nm)
Pore-region water oxygens
R1
4
2
0
1000
500
0
R2
4
2
0
1000
500
0
R3
4
2
0
1000
500
0
R4
4
2
0
1000
500
0
R5
4
2
0
1000
500
0
0 100 200 300 400 500 600
Time (ns)
0 100 200 300 400 500 600
Time (ns)

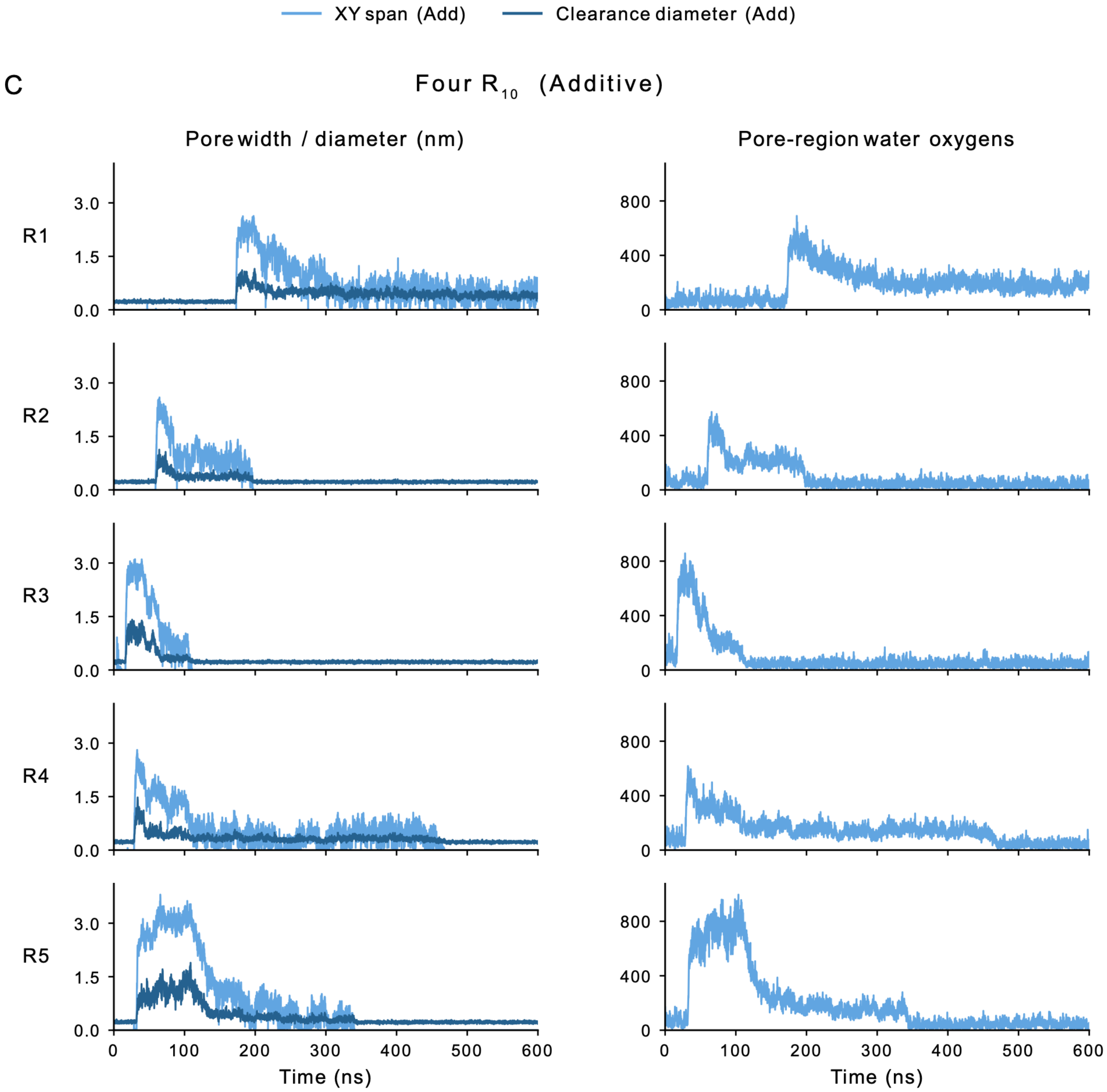

XY span (Add)
Clearance diameter (Add)
C
Four $R_{10}$ (Additive)
Pore width / diameter (nm)
Pore-region water oxygens
R1
3.0
1.5
0.0
800
400
0
R2
3.0
1.5
0.0
800
400
0
R3
3.0
1.5
0.0
800
400
0
R4
3.0
1.5
0.0
800
400
0
R5
3.0
1.5
0.0
800
400
0
0 100 200 300 400 500 600
Time (ns)
0 100 200 300 400 500 600
Time (ns)

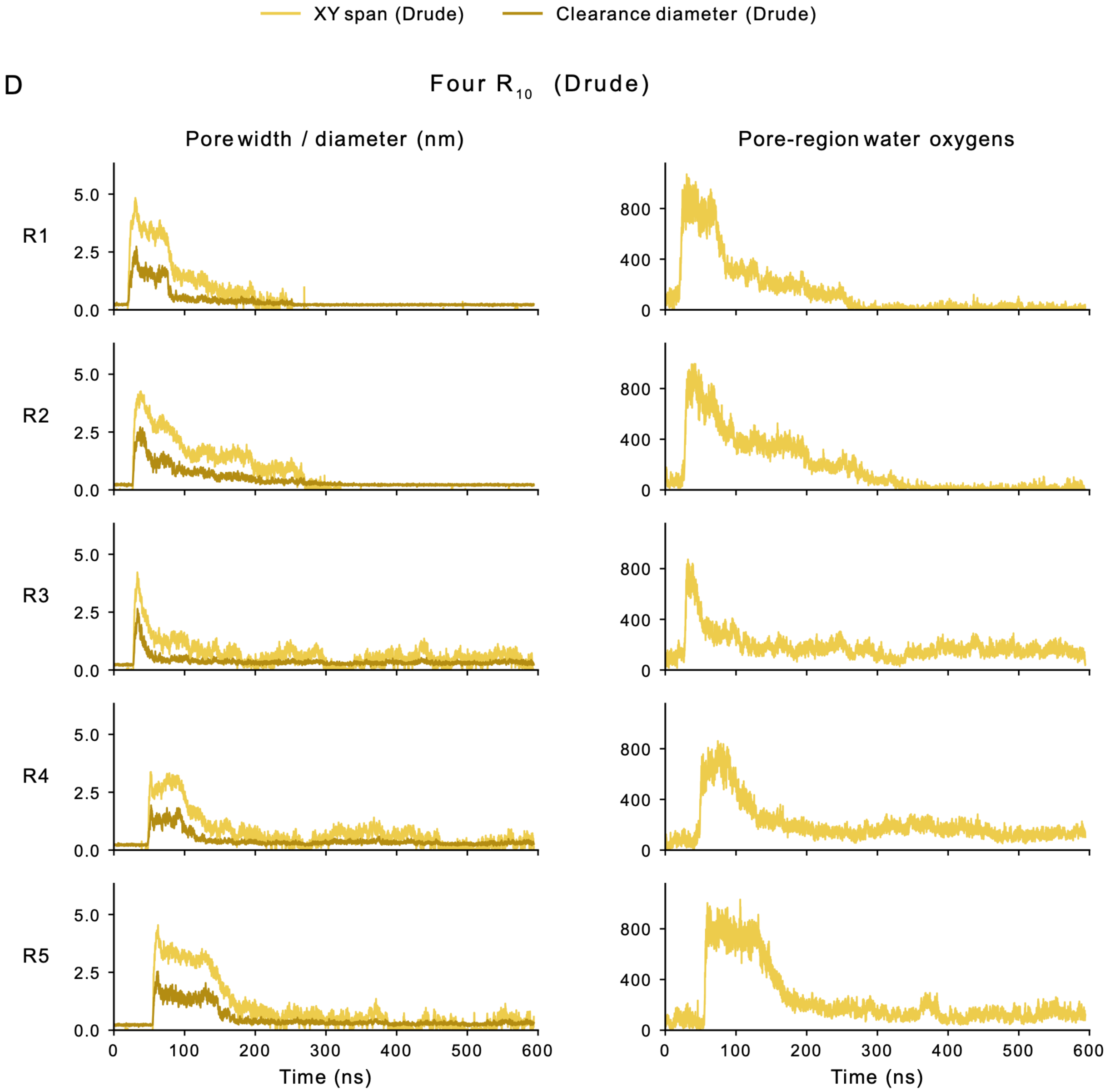


(A) Single $R_{10}$, additive force field. (B) Single $R_{10}$, Drude force field. (C) Four $R_{10}$, additive force field. (D) Four $R_{10}$, Drude force field. Each row shows one replica (R1–R5) over the 0–600 ns simulation window. The left column compares the XY span (blue for additive and yellow for Drude) with the clearance diameter (solid blue for additive and sold yellow for Drude). The right column shows corresponding time evolution of water oxygen atoms in the pore region.

**Figure S9. Evolution of pore morphology in the lipid bilayer of four-$R_{10}$ peptide system in replica R3.**

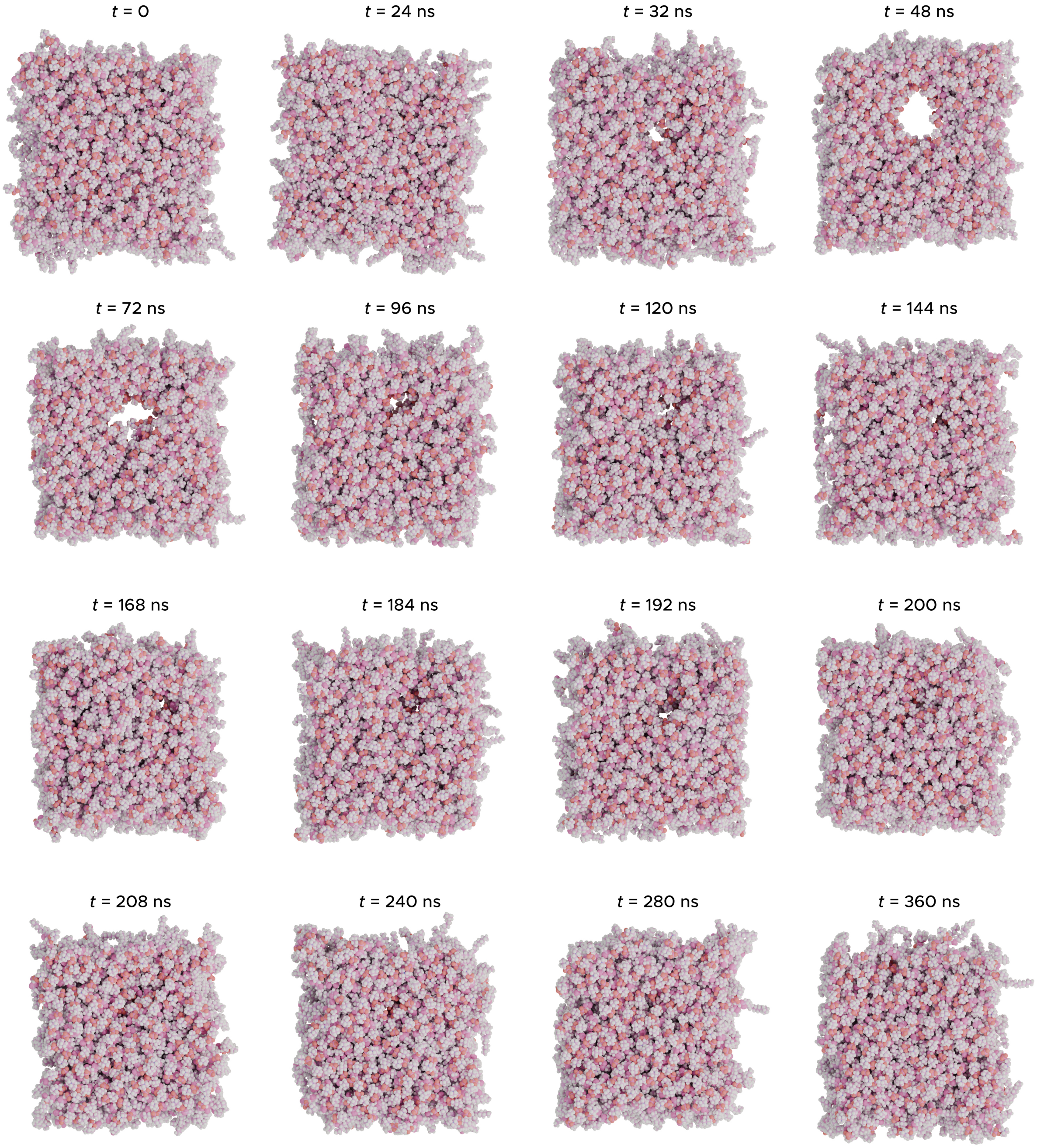


Selected simulation snapshots viewed along the membrane normal show pore opening, expansion, and subsequent narrowing. The opening changes shape over the trajectory and is irregular and elongated at some stages, as illustrated by t=72ns. Labels indicate trajectory frame numbers.

### Supplementary tables:

#### Table S1. Compartment-specific ion populations and charge balance during $R_{10}$ translocation

C1′ and C2′ denote two aqueous compartments in the simulation box. The ion-only imbalance is

$$|\Delta N_{\text{ions}}| = \left|\left(N_{+,C1'} - N_{-,C1'}\right) - \left(N_{+,C2'} - N_{-,C2'}\right)\right|,$$

where $N_+$ and $N_-$ denote the numbers of cation and anion in compartments C1’ and C2’, respectively and $|\Delta N_{\text{ions}}|$ represents the difference in net ionic charge between the two compartments. Net charge includes the ions and $R_{10}$, and the signed total charge imbalance is Q(C1′) − Q(C2′).

| System | Translocation (T) | $Na^+$ C1′ | $Na^+$ C2′ | $Cl^-$ C1′ | $Cl^-$ C2′ | $R_{10}$ charge C1′ (e) | $R_{10}$ charge C2′ (e) | Net charge C1′ (e) | Net charge C2′ (e) | Total imbalance (e) | $\lvert\Delta N\rvert$ |
|---|---|---|---|---|---|---|---|---|---|---|---|
| Single $R_{10}$ additive | Before (T) | 10 | 10 | 11 | 19 | +10 | 0 | +9 | −9 | +18 | 8 |
| Single $R_{10}$ additive | After 1st (T) | 10 | 10 | 11 | 19 | 0 | +10 | −1 | +1 | −2 | 8 |
| Single $R_{10}$ Drude | Before (T) | 27 | 9 | 14 | 32 | +10 | 0 | +23 | −23 | +46 | 36 |
| Single $R_{10}$ Drude | After 1st (T) | 27 | 9 | 14 | 32 | 0 | +10 | +13 | −13 | +26 | 36 |
| Four $R_{10}$ additive | Before (T) | 6 | 7 | 37 | 16 | +40 | 0 | +9 | −9 | +18 | 22 |
| Four $R_{10}$ additive | After 1st (T) | 6 | 7 | 37 | 16 | +30 | +10 | −1 | +1 | −2 | 22 |
| Four $R_{10}$ Drude | Before (T) | 9 | 27 | 33 | 43 | +40 | 0 | +16 | −16 | +32 | 8 |
| Four $R_{10}$ Drude | After 1st (T) | 9 | 27 | 33 | 43 | +30 | +10 | +6 | −6 | +12 | 8 |
| Four R10 Drude | After 2nd (T) | 9 | 27 | 33 | 43 | +20 | +20 | −4 | +4 | −8 | 8 |

#### Table S2. Preliminary screening of transmembrane potentials and final system compositions used for production simulations in this study.

In panels A–D, $|\Delta V|$ is the transmembrane potential. Lz is the box length along the membrane normal. NaCl pairs are added salt formula units. The $Cl^-$ counterion column gives the number of additional $Cl^-$ used to neutralize the peptide charge.

##### A. Screening of ionic-imbalance at fixed box length

Lz = 19.3 nm. NaCl loading is fixed within the additive and single-$R_{10}$ Drude series. The four-$R_{10}$ Drude series varies both NaCl concentration and ionic imbalance.

| Force field | R10 peptides | Lz (nm) | $Na^+$ ions | $Cl^-$ ions | Total charge imbalance (e) | $\lvert\Delta V\rvert$ (V) |
| --- | --- | --- | --- | --- | --- | --- |
| Additive | 4 | 19.3 | 22 | 62 | 12 | **1.4** |
| Additive | 4 | 19.3 | 22 | 62 | 14 | **1.89** |
| Additive | 4 | 19.3 | 22 | 62 | 16 | **2.18** |
| Additive | 4 | 19.3 | 22 | 62 | 18 | **2.8** |
| Additive | 1 | 19.3 | 20 | 30 | 14 | **1.4** |
| Additive | 1 | 19.3 | 20 | 30 | 16 | **1.7** |
| Additive | 1 | 19.3 | 20 | 30 | 18 | **2.08** |
| Additive | 1 | 19.3 | 20 | 30 | 20 | **2.2** |
| Drude | 4 | 19.3 | 28 | 68 | 24 | **1.2** |
| Drude | 4 | 19.3 | 34 | 74 | 30 | **1.89** |
| Drude | 4 | 19.3 | 36 | 76 | 32 | **2.07** |
| Drude | 4 | 19.3 | 38 | 78 | 34 | **2.2** |
| Drude | 1 | 19.3 | 21 | 31 | 14 | **0.8** |
| Drude | 1 | 19.3 | 21 | 31 | 16 | **0.9** |
| Drude | 1 | 19.3 | 21 | 31 | 18 | **1.02** |
| Drude | 1 | 19.3 | 21 | 31 | 20 | **1.1** |
| Drude | 1 | 19.3 | 21 | 31 | 22 | **1.2** |
| Drude | 1 | 19.3 | 21 | 31 | 24 | **1.3** |
| Drude | 1 | 19.3 | 21 | 31 | 26 | **1.4** |
| Drude | 1 | 19.3 | 21 | 31 | 28 | **1.5** |

#### B. Box length at fixed ionic imbalance and NaCl pair count

| Force field | R10 peptides | Lz (nm) | $Na^+$ ions | $Cl^-$ ions | Total charge imbalance (e) | $\|\Delta V\|$ (V) |
|---|---|---|---|---|---|---|
| Additive | 4 | 19.3 | 22 | 62 | 16 | **2.18** |
| Additive | 4 | 22.1 | 22 | 62 | 16 | **2.08** |
| Additive | 4 | 24.1 | 22 | 62 | 16 | **1.91** |
| Additive | 4 | 24.5 | 22 | 62 | 16 | **1.85** |
| Additive | 4 | 26.1 | 22 | 62 | 16 | **1.80** |

#### C. NaCl loading at fixed box length and ionic imbalance

| Force field | R10 peptides | Lz (nm) | $Na^+$ ions | $Cl^-$ ions | Total charge imbalance (e) | $\|\Delta V\|$ (V) |
|---|---|---|---|---|---|---|
| Additive | 4 | 19.3 | 10 | 50 | 16 | **1.87** |
| Additive | 4 | 19.3 | 13 | 53 | 16 | **1.98** |
| Additive | 4 | 19.3 | 15 | 55 | 16 | **2.02** |
| Additive | 4 | 19.3 | 22 | 62 | 16 | **2.18** |

#### D. Ionic imbalance at higher NaCl loading

| Force field | R10 peptides | Lz (nm) | $Na^+$ ions | $Cl^-$ ions | Total charge imbalance (e) | $\|\Delta V\|$ (V) |
|---|---|---|---|---|---|---|
| Drude | 1 | 19.3 | 36 | 46 | 40 | **1.80** |
| Drude | 1 | 19.3 | 36 | 46 | 42 | **1.80** |
| Drude | 1 | 19.3 | 36 | 46 | 44 | **1.90** |
| Drude | 1 | 19.3 | 36 | 46 | 46 | **2.05** |
| Drude | 1 | 19.3 | 36 | 46 | 50 | **2.10** |
| Drude | 1 | 19.3 | 36 | 46 | 54 | **2.20** |
| Drude | 1 | 19.3 | 36 | 46 | 56 | **2.40** |
| Drude | 1 | 19.3 | 36 | 46 | 60 | **2.60** |

#### E. Finalized production systems before translocation

| Force field | R10 peptides | Lz (nm) | Na+ | $Cl^-$ | Ion-only $\|\Delta N\|$ | Total charge imbalance (e) |
|---|---|---|---|---|---|---|
| Additive | 1 | 19.3 | 20 | 30 | 8 | +18 |
| Drude | 1 | 19.3 | 36 | 10 | 36 | +46 |
| Additive | 4 | 19.3 | 13 | 40 | 22 | +18 |
| Drude | 4 | 19.3 | 36 | 40 | 8 | +32 |
